# High-intensity static stretching induces concurrent adaptations in neural drive and muscle-tendon mechanical properties

**DOI:** 10.64898/2026.12.04.771393

**Authors:** André Brand Bezerra Coutinho, Hélio V. Cabral, Maria Clara Albuquerque Brandão, Francesco Negro, Liliam Fernandes de Oliveira

## Abstract

High-intensity static stretching increases range of motion (ROM) and can reduce maximal force production, yet how mechanical and neural adaptations occur concurrently remains unclear. This study investigated acute neuromechanical adaptations in the triceps surae following high-intensity passive static stretching. Thirteen healthy women performed five 60 s bouts of passive ankle dorsiflexion at maximal tolerable intensity. Before and after stretching, maximal voluntary isometric contraction (MVC) torque, ankle ROM, and shear modulus of the gastrocnemius lateralis and Achilles tendon were assessed. High-density surface electromyograms from the gastrocnemius medialis and soleus were decomposed into motor unit spike trains to characterize discharge behavior and common synaptic input during contractions at 10% of pre-stretching MVC. Stretching reduced peak MVC (Cohen’s d_av_ = −0.58, 95% CI [−1.03, −0.13]), muscle (−0.56 [−1.11, 0.00]) and tendon (−0.82 [−1.41, −0.23]) shear modulus, and increased ROM (0.77 [0.43, 1.11]). Mean discharge rate increased for all identified (estimated marginal mean difference = 0.68 [0.03, 1.34] pps) and tracked motor units (0.75 [0.33, 1.16] pps). Importantly, increases in discharge rate of tracked units exceeded those predicted from changes in MVC after stretching. Coherence decreased within the α (−1.19 [−1.97, −0.41]) and β (−1.24 [−1.98, −0.50]) bands. Within-participant analyses revealed positive associations between MVC torque and Achilles tendon shear modulus, and α and β band coherence. ROM correlated inversely with muscle-tendon shear modulus. These findings demonstrate concurrent mechanical and neural adaptations, suggesting motor neuron discharge output and oscillatory components of common synaptic input adapt differently during torque production under altered muscle-tendon mechanical conditions.

## INTRODUCTION

Static stretching is widely incorporated into exercise and rehabilitation programs to increase range of motion (ROM), improve flexibility and enhance tolerance to muscle elongation (Behm et al., 2016, 2021b; Freitas et al., 2018; Støve; Hirata; Palsson, 2019). However, improvements in ROM following prolonged static stretching may be accompanied by an acute reduction in maximal muscle force-generating capacity (Behm et al., 2016; Kay; Blazevich, 2012). The magnitude of this transient force decrease depends on the characteristics of the stretching protocol, including its duration and intensity, with high-intensity stretching potentially producing more pronounced acute alterations (Albarello et al., 2025; Fukaya et al., 2020; Kay; Blazevich, 2012; Simic; Sarabon; Markovic, 2013). Both neural mechanisms (Hirono et al., 2025; Mazzo et al., 2021; Trajano et al., 2013, 2020; Ye; Beck; Wages, 2016) and mechanical changes within the muscle-tendon unit (Chaabene et al., 2019; Nakamura et al., 2014; Taniguchi et al., 2015) have been proposed to contribute to this reduction in force. Nevertheless, how these neural and mechanical alterations interact following high-intensity static stretching remains poorly understood.

Changes in mechanical properties of the muscle-tendon unit represent one potential mechanism underlying the functional effects of stretching. Previous studies combining ultrasound and dynamometry have reported acute reductions in passive muscle-tendon stiffness and alterations in the viscoelastic behavior of muscular and tendinous tissues following static stretching (Kubo; Kanehisa; Fukunaga, 2002; Morse et al., 2008; Trajano; Nosaka; Blazevich, 2017). Such alterations may contribute to both the increase in ROM and changes in force transmission following stretching (Konrad; Tilp, 2014; Kay; Blazevich, 2012). Shear-wave elastography provides another approach to quantify such mechanical responses noninvasively by measuring the tissue shear modulus, which provides an index of stiffness (Bercoff; Tanter; Fink, 2004). Indeed, Supersonic Shear-wave Imaging (SSI) elastography has demonstrated good reliability for assessing the mechanical properties of the triceps surae muscles and Achilles tendon (Aubry et al., 2013; Brandão; Teixeira; Oliveira, 2023; Brum et al., 2014; Eby et al., 2013). Studies using an isokinetic dynamometer in which the ankle was passively dorsiflexed near its maximal ROM have reported reductions in gastrocnemius shear modulus following stretching (Nakamura et al., 2014; Freitas et al., 2015), whereas other stretching protocols (e.g., single-leg heel-drop) have produced little or no changes (Brandão; Teixeira; Oliveira 2023). Findings regarding the Achilles tendon are similarly inconsistent, with increases (Zhou; Liu; Zhang, 2019) or no significant changes (Brandão, Teixeira; Oliveira, 2023) in its stiffness reported following stretching. These contradictory findings on stiffness alterations after stretching might be explained by differences in the stretching method, joint position, duration, and intensity (Fukaya et al., 2024). Therefore, the extent to which high-intensity stretching simultaneously alters the mechanical properties of the muscular and tendinous components of the triceps surae remains unclear.

Neural alterations may also contribute to the acute changes in force production following static stretching. Previous studies using global measures of neuromuscular activation have suggested reductions in neural drive following prolonged stretching. For example, Trajano et al. (2013) reported an ∼8% reduction in triceps surae electromyogram (EMG) amplitude normalized to the M-wave during maximal plantarflexion following static stretching and attributed part of the force deficit to reduced neural activation. Stretching may also modify proprioceptive feedback and spinal excitability through changes in the mechanical state of muscles and tendons (Kay; Blazevich, 2012; Trajano; Nosaka; Blazevich, 2017). However, global surface EMG amplitude and other global measures cannot determine how the discharge behavior of individual spinal motor neurons is reorganized following stretching (Farina et al., 2010; Keenan et al., 2005; Lulic-Kuryllo et al., 2021; Martinez-Valdes et al., 2018). High-density surface electromyography (HDsEMG) decomposition provides noninvasive access to the discharge times of individual motor units and therefore enables more direct investigation of alpha motor neuron output (Farina et al., 2016; Valli et al., 2024). Using this approach, Mazzo et al. (2021) found that motor unit discharge rates and estimates of neural drive to plantar flexors increased during a low-force contraction following repeated static stretching. Similarly, increases in mean discharge rate (Hirono et al., 2025) and peak discharge rate (Trajano et al., 2020) have been reported in the rectus femoris and soleus, respectively, following passive stretching. These observations indicate that the neural response to stretching cannot necessarily be characterized as a generalized suppression of motor neuron output and may depend on both the characteristics of the stretching protocol and the force demands of the subsequent task. Increases in motor unit discharge rate during submaximal contractions may represent an adjustment in motor neuron output required to compensate for alterations in the force-generating properties of the muscle-tendon unit (Mazzo et al., 2021). However, given the positive relationship between contraction intensity and motor unit discharge rate (Inglis et al., 2025), the reduction in maximal force production following stretching may itself partly account for the increase in discharge rate required to maintain the same absolute force. Whether the magnitude of the increase in motor unit discharge rate following stretching exceeds that expected from changes in relative contraction intensity remains unclear.

Beyond the discharge behavior of individual motor units, stretching may also influence the organization of synaptic inputs shared across the spinal motor neuron pool. Spinal motor neurons integrate multiple sources of descending and sensory input (Ishizuka et al., 1979; Liddell; Sherrington, 1925; Sherrington, 1925), a substantial proportion of which is shared across motor neurons and constitutes the effective neural drive controlling muscle force (Farina; Negro; Dideriksen, 2014; Farina; Negro, 2015; Hug et al., 2023). Coherence between motor unit spike trains can be used to characterize the oscillatory components of this common synaptic input across different frequency bands (Cabral et al., 2024a, 2024b; Castronovo et al., 2015; Maillet et al., 2022; Negro; Farina, 2012; Negro; Yavuz; Farina, 2016; Rossato et al., 2022). Of particular relevance to stretching, the mechanical state of the muscle-tendon unit can influence proprioceptive feedback and thereby modify the synaptic input received by spinal motor neurons (Christakos; Papadimitriou; Erimaki, 2006; Cresswell; Löscher, 2000; Lippold, 1971, 1970). Indeed, increasing tibialis anterior muscle length has been shown to reduce common synaptic input in the α band (5–15 Hz) during low-force dorsiflexion contractions (Cabral et al., 2024b). More recently, alterations in ankle position and triceps surae length were also shown to modulate common synaptic inputs to plantar flexor motor neurons, including reductions in α band coherence when the muscles were positioned at longer lengths (Yu; Levine; Pons, 2025). Oscillations within this frequency range encompass components associated with physiological tremor and are strongly influenced by peripheral sensorimotor feedback (Christakos; Papadimitriou; Erimaki, 2006; Conway et al., 1995a; Cresswell; Löscher, 2000; Laine; Yavuz; Farina, 2014; Yavuz et al., 2015). Common inputs at lower frequencies, particularly within the δ band, contribute substantially to voluntary force generation (Cabral et al., 2025; De Luca et al., 1982; Negro; Holobar; Farina, 2009), whereas β band oscillations have been associated predominantly with descending corticospinal pathways (Baker; Olivier; Lemon, 1997; Bräcklein et al., 2022; Conway et al., 1995b; Negro; Farina, 2011). Although these frequency bands should not be considered exclusive markers of specific neural pathways, their simultaneous assessment provides insight into how the common synaptic input to motor neurons changes across experimental conditions. Whether stretching-induced alterations in muscle-tendon mechanical properties are accompanied by changes in the oscillatory components of common synaptic input to the triceps surae motor neuron pool remains unknown.

The aim of the present study was to investigate the neural and mechanical acute adaptations of the triceps surae following high-intensity passive static stretching and to determine how these adaptations relate to changes in maximal torque production and ankle ROM. Mechanical acute adaptations were assessed from the shear modulus of the gastrocnemius lateralis and Achilles tendon, whereas neural acute adaptations were characterized from the discharge behavior of individual motor units identified from the gastrocnemius medialis and soleus, and from the oscillatory components of common synaptic input estimated from coherence between motor unit spike trains pooled across both muscles. In a complementary analysis, we examined whether the changes in motor unit mean discharge rate exceeded those predicted from changes in relative contraction intensity following stretching. We further examined within-participant associations between these neural and mechanical variables and maximal plantarflexion torque and ankle ROM before and after stretching. We hypothesized that high-intensity static stretching would increase ankle ROM and reduce maximal plantarflexion torque and muscle-tendon shear modulus. Based on previous observations of motor unit adaptations following stretching (Mazzo et al., 2021; Hirono et al., 2025; Trajano et al., 2020) and changes in musculotendinous mechanical properties (Nakamura et al., 2014; Freitas et al., 2015; Zhou; Liu; Zhang, 2019), we further expected stretching to alter both motor unit discharge behavior and the organization of common synaptic input to the triceps surae motor neuron pool.

## MATERIALS AND METHODS

### Participants

The study was approved by the Ethics Committee of Hospital Clementino Fraga Filho (approval number 3.672.989) and was conducted in accordance with the latest revision of the Declaration of Helsinki. Thirteen healthy women (age: 25 ± 4 years, body mass: 61.70 ± 11.42 kg, and height: 164.33 ± 6.05 cm) participated in the study. We included only women because this study was part of a larger research project investigating the chronic effects of stretching. Owing to recruitment restrictions during the COVID-19 pandemic, participants were recruited by convenience sampling, resulting in a sample composed exclusively of women. Participants were eligible if they had not engaged in any stretching program for at least one year and had no history of musculoskeletal injury affecting the lower limbs. All individuals received detailed information about the experimental procedures and provided written informed consent.

### Instrumentation

Ultrasound imaging with elastography was performed using an Aixplorer system (version 11, SuperSonic Image, Aix-en-Provence, France). The ultrasound system was used both to assist with electrode grid placement and to assess mechanical properties of the muscle-tendon unit. A 40 mm linear-array transducer operating at 2–10 MHz was used for evaluation of the gastrocnemius lateralis, while a 60 mm linear-array transducer operating at 4–15 MHz was used for assessment of the Achilles tendon. Ultrasound gel (Ultrex gel, Farmativa Indústria e Comércio Ltda, Rio de Janeiro, Brazil) was applied to ensure adequate acoustic coupling between the probe and the skin surface. The reliability of SSI elastography measurements of the triceps surae muscle-tendon unit obtained with the same equipment and operator has previously been reported by our group (Brandão; Teixeira; Oliveira, 2023), showing high intra-operator reliability with ICC values ranging from 0.911 to 0.996 for gastrocnemius and 0.934 to 0.985 for the Achilles tendon.

An isokinetic dynamometer (Biodex System 4 Pro, Biodex Medical Systems Inc, New York, USA) was used to perform the passive stretching protocol and to record maximal voluntary isometric contractions (MVCs) and submaximal isometric plantarflexion contractions.

HDsEMG signals were recorded in monopolar mode at a sampling rate of 2,000 Hz using a wireless amplifier (MuoviPro, OT Bioelettronica SRL, Turin, Italy). Two electrode grids with 32 channels each (arranged in 8 rows × 4 columns, 10 mm inter-electrode distance, GR10MM0804, OT Bioelettronica SRL, Turin, Italy) were positioned over the gastrocnemius medialis and soleus muscles (see details in *Experimental Protocol*). The torque produced by the participants during dynamometer protocols was acquired simultaneously with HDsEMG using an auxiliary analog channel in the wireless amplifier.

### Experimental protocol

The experimental protocol consisted of two visits to the Laboratory of Neurophysiology and Muscle Mechanics at the Biomedical Engineering Program (COPPE/UFRJ). During the first visit, participants were familiarized with the MVC and submaximal isometric plantarflexion protocols performed on the isokinetic dynamometer. The familiarization consisted of performing two MVCs followed by isometric low-level submaximal contractions using the same visual feedback as in the experimental protocol. The familiarization session ensured that participants could confidently perform the experimental protocol while using visual feedback. The second visit took place within 48 h of the first one. During the second visit, the passive stretching protocol was performed, and all measurements were acquired before and immediately after the intervention. A schematic overview of the experimental timeline and data acquisition steps is provided in **Figure 1c**.

**Figure 1.**
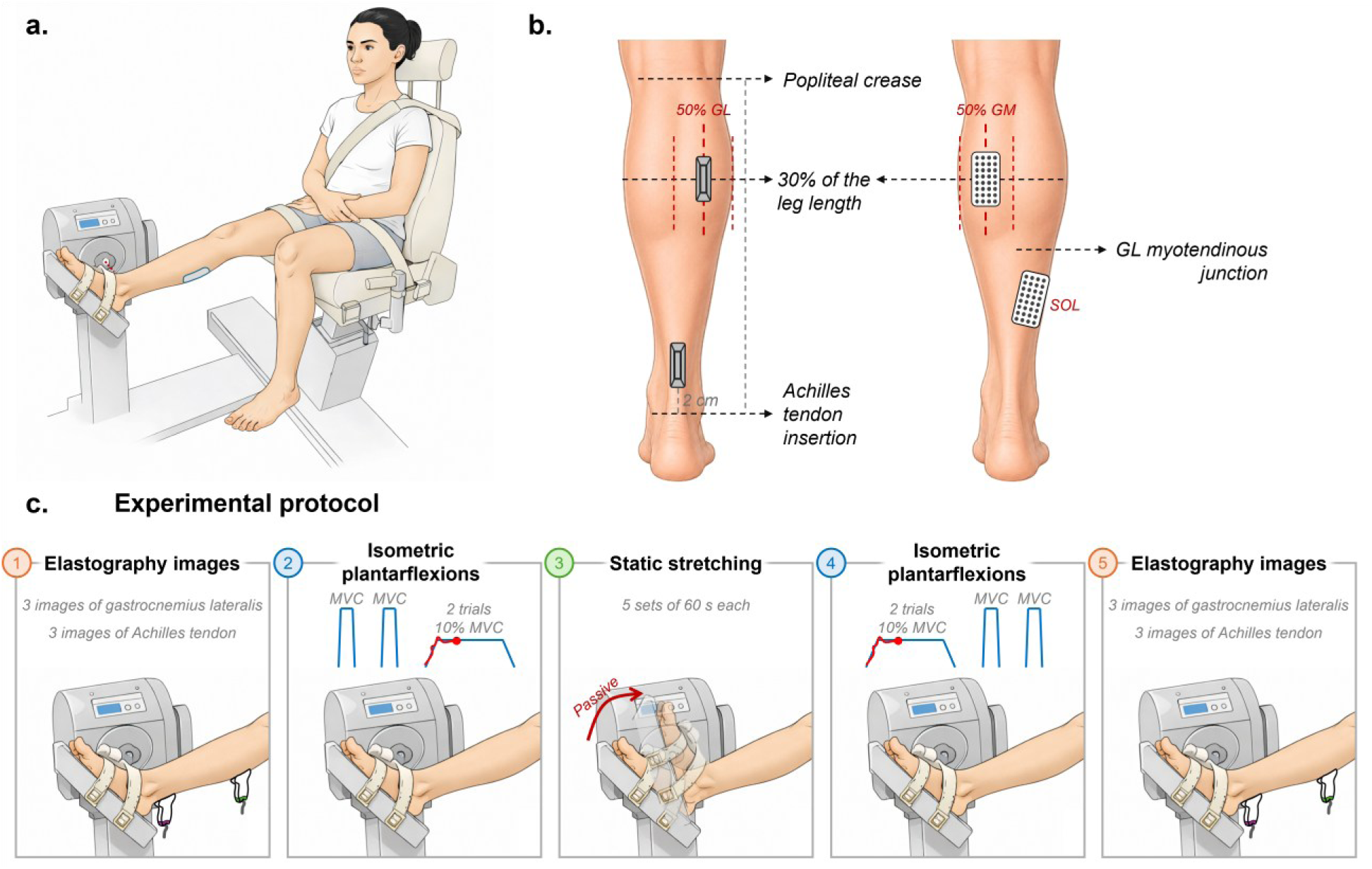
Experimental setup and protocol. (a) Participant positioning on the isokinetic dynamometer during the passive static stretching protocol. (b) Locations of the shear-wave elastography measurements for the gastrocnemius lateralis (GL) and Achilles tendon, and placement of the high-density surface electromyography (HDsEMG) grids over the gastrocnemius medialis (GM) and soleus (SOL). (c) Experimental timeline showing the sequence of procedures: (1) pre-stretch mechanical assessment, (2) pre-stretch neural assessment, (3) passive static stretching protocol, (4) post-stretch neural assessment, and (5) post-stretch mechanical assessment. The image in panel (a) was generated by the authors (H.V.C) using PowerPoint and improved using ChatGPT (https://chat.openai.com/).

#### Passive stretching protocol

For both the stretching protocol and data collection, participants were positioned on the isokinetic dynamometer with the right knee fully extended and the hip flexed at 75° (**Figure 1a**). The foot was secured to the footplate using Velcro straps, and the lateral malleolus was aligned as coaxially as possible with the axis of rotation of the dynamometer. The ankle joint angle was defined as 0° when the angle between the footplate and the ground was 90°. The passive static stretching protocol (step 3 in **Figure 1c**) consisted of five sets of 60 s ankle dorsiflexion (Konrad et al., 2019). In each set, the dynamometer passively dorsiflexed the ankle to the point of maximal tolerable discomfort, as reported by the participant. A 20 s rest interval was provided between sets.

#### Mechanical assessment

Mechanical properties of the muscle-tendon unit were assessed before and after the passive stretching protocol using SSI elastography. Initially, participants lay prone on a stretcher, and reference marks were drawn on the skin of the right lower limb to ensure consistent probe placement across measurements. For the gastrocnemius lateralis, elastography measurements were obtained at 30% of leg length, defined as the distance between the popliteal crease and the lateral malleolus (Lima et al., 2017) (**Figure 1b**, left). For the Achilles tendon, measurements were obtained 2 cm proximal to its distal insertion, which was identified using B-mode ultrasound imaging (Lima et al., 2017) (**Figure 1b**, left). Participants were then seated on the isokinetic dynamometer in the same position used during the stretching protocol, and the footplate was adjusted to set the ankle angle at 15° of plantarflexion. For each structure (Achilles tendon and gastrocnemius lateralis), one elastography video lasting 10 s was acquired, with the transducer positioned longitudinally relative to the tissue fibers. Mechanical assessments were performed immediately before and approximately 10 min after completion of the stretching protocol (steps 1 and 5 in **Figure 1c**).

#### Neural assessment

HDsEMG signals were recorded from the gastrocnemius medialis and the soleus muscles to assess the neural properties of the triceps surae before and after the passive stretching protocol (steps 2 and 4 in **Figure 1c**). For the gastrocnemius medialis, the grid of electrodes was positioned such that its longitudinal midline was aligned with the line dividing the muscle into two halves, while the transverse midline was located at 30% of the leg length (**Figure 1b**, right). For the soleus, the electrode grid was placed just below the myotendinous junction of the gastrocnemius lateralis muscle (**Figure 1b**, right). Participants first performed two MVCs of plantarflexion lasting 5 s each, with a 3-min rest interval between trials. The highest MVC value was used to determine the target torque for the subsequent submaximal contractions. Participants then performed two submaximal plantarflexion contractions at 10% MVC (step 2 in **Figure 1c**). Following a visual target on a computer monitor, participants increased torque from 0% to 10% MVC at a rate of 5% MVC/s (ramp-up phase), maintained the target torque for 40 s (plateau phase), and then decreased from 10% to 0% MVC at a rate of −5% MVC/s (ramp-down phase). After completion of the stretching protocol, participants repeated the submaximal contractions at 10% MVC using the MVC value obtained before stretching as the reference. Finally, two additional MVCs were performed to assess changes in maximal torque production following stretching (step 4 in **Figure 1c**).

### Data analysis

All data analyses were performed using MATLAB (version R2019a, MathWorks, USA).

#### Functional properties

To quantify changes in maximal torque production before and after stretching, the peak value of MVC trials was calculated. For the submaximal plantarflexion contractions, only the plateau phase was considered for torque analysis (central 40 s). The torque signal was first low-pass filtered using a second-order order Butterworth filter with a cutoff frequency of 15 Hz. Torque steadiness was quantified by calculating the coefficient of variation of torque (standard deviation divided by average). The ankle ROM was measured just before and after the stretching protocol.

#### Mechanical properties

Young’s modulus (E) was obtained directly from the equipment using the Q-box measurement function. For the gastrocnemius lateralis muscle, a circular region of interest (ROI) with approximately 1 cm in diameter was used. For the Achilles tendon, a polygon-shaped ROI was manually drawn following the boundaries of the tendon, between the superficial and deep aponeuroses, within the elastography mapping area. For each elastography video, three frames were selected at approximately 40%, 60%, and 80% of the total acquisition time in order to avoid potential artifacts occurring at the beginning of the recording. After exporting the data, these values were divided by three to obtain the shear modulus (µ) (Bercoff; Tanter; Fink, 2004).

#### Neural properties

Only HDsEMG signals recorded during the plateau phase of the contractions were considered for neural analysis. Monopolar HDsEMG signals were band-pass filtered using a third-order Butterworth filter (20-500 Hz) and visually inspected to identify channels with poor quality or movement artifacts, which were excluded from further analysis. HDsEMG signals were then decomposed into individual motor unit spike trains using a convolutive blind-source separation method (Negro et al., 2016). Following automatic decomposition, discharge times producing non-physiological discharge rates (i.e., < 4 pps or > 50 pps; Negro, Holobar and Farina, 2009) were manually corrected by an experienced operator through an iterative editing procedure, after which motor unit spike trains were re-estimated (Hug et al., 2021). To identify the same motor units before and after stretching, motor unit tracking was performed by applying the separation vectors obtained from one condition (e.g., pre-stretching) to the HDsEMG signals recorded in the other condition (e.g., post-stretching), and vice versa (Cabral et al., 2024a; Mazzo et al., 2021; Oliveira; Negro, 2021). These separation vectors define the spatiotemporal matched filters required to reconstruct the discharge times of individual motor units and are unique for each motor unit.

For tracked and non-tracked motor units, the instantaneous discharge rate was computed as the inverse of the inter-spike intervals, and the mean discharge rate was obtained by averaging the instantaneous discharge rate values. Discharge variability was quantified as the coefficient of variation of the inter-spike interval. These parameters were calculated separately for each muscle (gastrocnemius medialis and soleus), and for the pooled motor units of both muscles, representing the triceps surae motor neuron pool.

To evaluate changes in common synaptic input following stretching, coherence analysis was performed as described by Cabral et al., 2026. Only tracked motor units were included in this analysis. Briefly, coherence was estimated between two cumulative spike trains (CSTs), each composed of two motor units, using Welch’s periodogram with a 1-s Hanning window and 95% overlap. To reduce the influence of motor unit selection, the analysis was repeated up to 100 times using random combinations of motor units to construct the CSTs, and the resulting spectra were averaged to obtain the pooled coherence estimate (Cabral et al., 2024b). The pooled coherence was transformed into z-scores (Gallet; Julien, 2011), and only z-score values exceeding the confidence level were considered for further analysis. The confidence level was defined as the mean z-score between 250 and 500 Hz, a frequency range in which no significant coherence is expected (Castronovo et al., 2015). The average z-transformed coherence was subsequently calculated within δ (1–5 Hz), α (5–15 Hz), and β (15–35 Hz) frequency bands. Because a minimum of four tracked motor units was required to estimate coherence, coherence analysis could not be performed separately for the gastrocnemius medialis and soleus in all participants. Therefore, tracked motor units from both muscles were pooled and considered as originating from the triceps surae motor neuron pool. Using this approach, eight participants had at least four tracked motor units and were included in the coherence analysis.

### Statistics

All statistical analyses were conducted in R (version 4.4.2) within the RStudio environment (Posit Team, 2024), with statistical significance set at α = 0.05. Individual data for all outcome variables and R code specifying the final models are provided in the Supplementary Material.

Normality of the within-participant pre-to-post differences was assessed for each participant-level outcome using Q–Q plots and Shapiro–Wilk tests. Paired-samples t-tests were used when the distribution of paired differences was approximately normal, whereas Wilcoxon signed-rank tests were used when this assumption was violated. Accordingly, Achilles tendon µ (µAT), ankle ROM, and average z-transformed coherence within the δ, α, and β frequency bands were compared between pre- and post-stretching conditions using paired-samples t-tests. Gastrocnemius lateralis µ (µGL), peak MVC torque, and torque steadiness were compared using Wilcoxon signed-rank tests.

Changes in motor unit mean discharge rate and coefficient of variation of the inter-spike interval were analyzed using linear mixed-effects models (LMMs), allowing individual motor units to be retained as observations while accounting for the hierarchical structure of the data and the unequal number of identified motor units across participants. Condition (pre- vs. post-stretching), muscle (gastrocnemius medialis vs. soleus), and their interaction were included as fixed effects. Candidate random-effects structures were specified according to the sources of statistical dependence inherent to the experimental design and evaluated based on convergence, singularity, and model fit using the Akaike and Bayesian information criteria. The final models included a participant-specific random intercept (i.e., *(1 | participant)*) and a random intercept and slope for condition at the participant-by-muscle level, with the covariance between intercepts and slopes constrained to zero (i.e., *(1 + post || participant:muscle)*). For the random-effects structure, condition was numerically coded as post (0 = pre-stretching; 1 = post-stretching). For the coefficient of variation of the inter-spike interval, the random intercept at the participant-by-muscle level was omitted because its estimated variance was negligible, and its removal improved model parsimony without compromising model fit (i.e., *(0 + post | participant:muscle)*). Separate models were fitted for all identified motor units and for motor units successfully tracked between conditions, with an additional motor unit-specific random intercept (i.e., *(1 | unit_id)*) included in the latter to account for repeated observations of the same motor units. Fixed effects were evaluated using Type III ANOVA, and estimated marginal mean differences and their 95% confidence intervals were obtained for relevant model contrasts, with the Kenward–Roger approximation used for denominator degrees of freedom in both analyses.

Because the target torque during the submaximal contractions was defined relative to the pre-stretching MVC, the reduction in MVC torque following stretching (see *Results*) resulted, on average, in a relative contraction intensity greater than 10% MVC during the post-stretching assessment. To investigate whether the increase in motor unit mean discharge rate following stretching exceeded that expected from the increase in relative contraction intensity, an additional analysis was performed using muscle-specific estimates derived from our recent meta-regression (Inglis et al., 2025). For each participant, the relative contraction intensity after stretching was recalculated by expressing the target torque as a percentage of the post-stretching MVC. The difference between the recalculated relative contraction intensity and 10% MVC was then multiplied by the corresponding meta-regression slope (0.092 and 0.069 pps/%MVC for the gastrocnemius medialis and soleus, respectively) to estimate the expected change in mean discharge rate. The predicted change was then subtracted from the mean discharge rate of each tracked motor unit in the post-stretching condition. The adjusted discharge rate values were analyzed using the same LMM described above for tracked motor units.

For participant-level paired comparisons, standardized effect sizes were quantified using Cohen’s *d* based on the square root of the average variance of the pre- and post-stretching measurements (Cohen’s *d_av_*) and are reported with 95% confidence intervals. For LMM analyses, the magnitude of changes between conditions was quantified from estimated marginal mean differences and their 95% confidence intervals. Repeated-measures correlations (Bakdash; Marusich, 2017) were used to assess within-participant associations between functional outcomes and mechanical or neural variables across the pre- and post-stretching conditions. Specifically, associations between peak MVC torque and mechanical (µAT and µGL) and neural (mean discharge rate, discharge variability, and average coherence within the δ, α and β bands) parameters were examined. Correlation analyses were determined for ankle ROM, and µAT and µGL, to test whether stretching-induced changes in ROM would be associated with changes in the mechanical properties of the muscle-tendon unit.

## RESULTS

### Functional properties

Functional parameters are presented in **Figure 2**. Peak MVC torque significantly decreased following stretching (Wilcoxon signed-rank test; n = 13; *p* = 0.005; Cohen’s *d_av_* = −0.58, 95% CI [−1.03, −0.13]; **Figure 2a**), whereas torque steadiness during submaximal contraction remained unchanged (Wilcoxon signed-rank test; n = 13; *p* = 0.376; Cohen’s *d_av_* = 0.07, 95% CI [−0.54, 0.68]; **Figure 2b**). In addition, ankle ROM significantly increased from 36.08° ± 6.11° (mean ± SD) to 40.92° ± 6.39° (paired t-test; n = 12; *p* < 0.001; Cohen’s *d_av_* = 0.77, 95% CI [0.43, 1.11]; Figure 2c).

**Figure 2.**
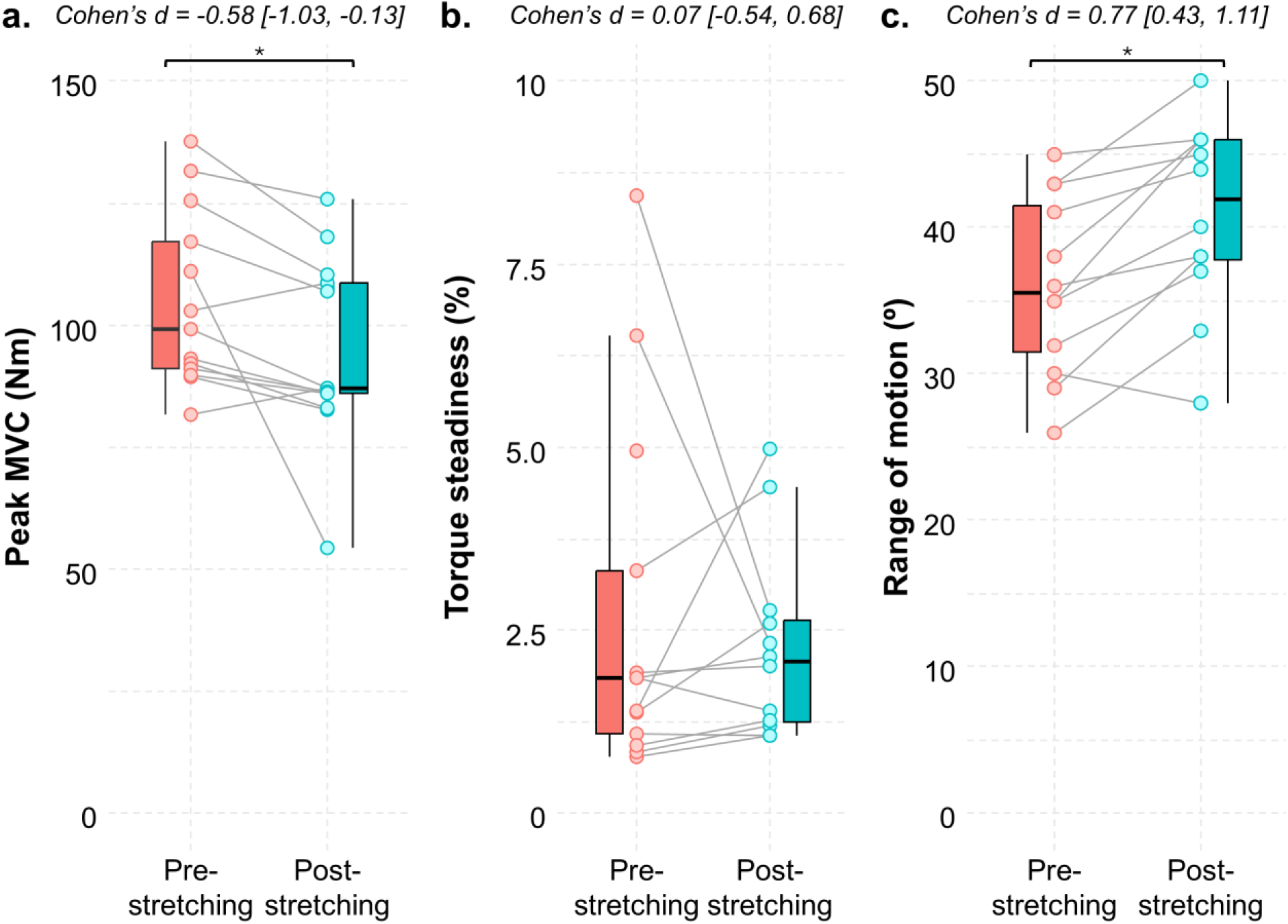
Functional responses to passive static stretching. Boxplots of peak torque during the maximal voluntary contraction (MVC) before and after stretching (a), coefficient of variation of torque during the submaximal contractions, representing torque steadiness (b), and ankle range of motion (ROM) before (orange) and after (green) stretching (c). Cohen’s d_av_ effect sizes are shown above each comparison. Horizontal lines and boxes represent the median and interquartile range, respectively, and whiskers extend to the most extreme observations within 1.5 times the interquartile range. * p < 0.05 indicates a significant difference between conditions.

### Mechanical properties

Representative SSI elastography images of the gastrocnemius lateralis muscle and Achilles tendon before and after stretching are shown in **Figure 3a**. In this representative participant, stiffness decreased following stretching from 11.4 to 9.8 kPa Young’s modulus (corresponding shear modulus values: 3.8 to 3.26 kPa) in the gastrocnemius lateralis and from 277.9 to 85.2 kPa (corresponding shear modulus values: 92.63 to 28.4 kPa) in the Achilles tendon. Group analyses confirmed these findings, with significant reductions following stretching in both µGL (Wilcoxon signed-rank test; n = 12; *p* = 0.034; Cohen’s *d_av_* = −0.56, 95% CI [−1.11, 0.00]; **Figure 3b**) and µAT (paired t-test; n = 12; *p* = 0.020; Cohen’s *d_av_* = −0.82, 95% CI [−1.41, −0.23]; **Figure 3c**).

**Figure 3.**
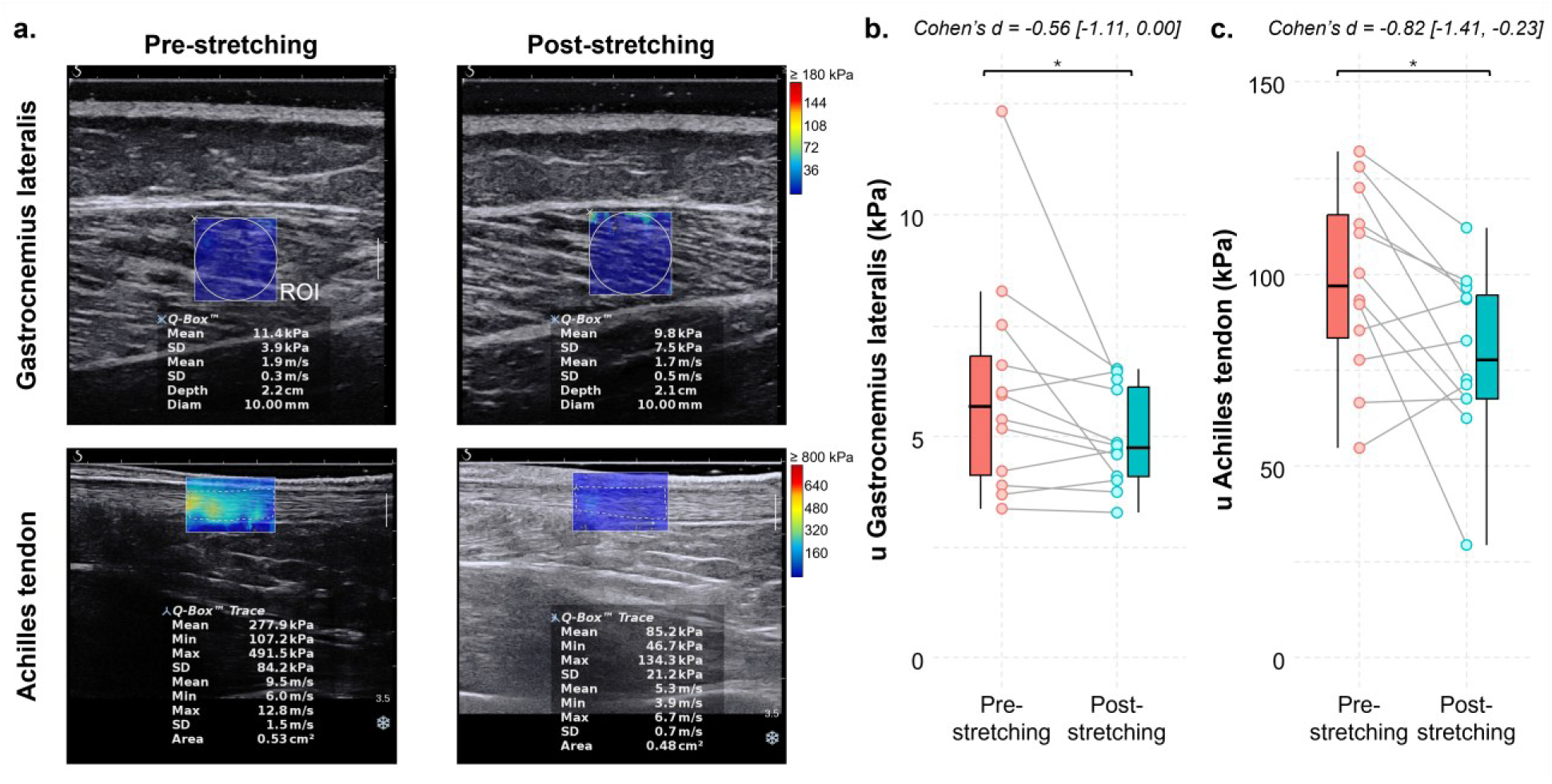
Mechanical responses to passive static stretching. (a) Representative shear-wave elastography images of the gastrocnemius lateralis muscle (top) and Achilles tendon (bottom) before and after stretching. The outlined regions indicate the regions of interest (ROIs) used to estimate tissue shear modulus. The values displayed in the images correspond to the Young’s modulus (kPa) provided by the system. Boxplots show the shear modulus (µ) of the gastrocnemius lateralis (b) and Achilles tendon (c) before (orange) and after (green) stretching. Cohen’s d_av_ effect sizes are shown above each comparison. Horizontal lines and boxes represent the median and interquartile range, respectively, and whiskers extend to the most extreme observations within 1.5 times the interquartile range. * p < 0.05 indicates a significant difference between conditions.

### Neural properties

On average, 5 ± 2 and 4 ± 2 motor units were identified from the gastrocnemius medialis before and after stretching, respectively, of which 3 ± 2 motor units per participant were successfully tracked between conditions. Similarly, 5 ± 2 and 4 ± 2 motor units were identified from the soleus before and after stretching, respectively, with 3 ± 2 motor units successfully tracked between conditions.

Representative examples of the smoothed instantaneous discharge rates of the gastrocnemius medialis and soleus before and after stretching are shown in **Figure 4a**. Motor units from both muscles exhibited higher discharge rates following stretching. At the group level, mean discharge rate significantly increased following stretching (LMM; main effect of condition; n = 13; *F*(1, 24.22) = 4.63; *p* = 0.042; EMM difference = 0.68, 95% CI [0.03, 1.34] pps), with no condition × muscle interaction (*F*(1, 24.22) = 0.18; *p* = 0.678; **Figure 4b**). Similar results were observed when the analysis was restricted to tracked motor units, with mean discharge rates increasing significantly following stretching (LMM; main effect of condition; n = 13; *F*(1, 21.73) = 13.80; *p* < 0.002; EMM difference = 0.75, 95% CI [0.33, 1.16] pps), with no significant condition × muscle interaction (*F*(1, 21.73) = 0.158; *p* = 0.695; **Figure 4c**). In contrast, discharge rate variability was not significantly affected by stretching when all identified motor units were analyzed (LMM; main effect of condition; *F*(1, 27.74) = 3.68; *p* = 0.065; EMM difference = 5.15, 95% CI [−0.35, 10.7] %), or when the analysis was restricted to tracked motor units (main effect of condition; *F*(1, 25.07) = 0.51; *p* = 0.480; EMM difference = 3.06, 95% CI [−5.73, 11.8] %). No significant condition × muscle interactions were observed in discharge rate variability for either all identified (*p* = 0.051) or tracked motor units (*p* = 0.422).

**Figure 4.**
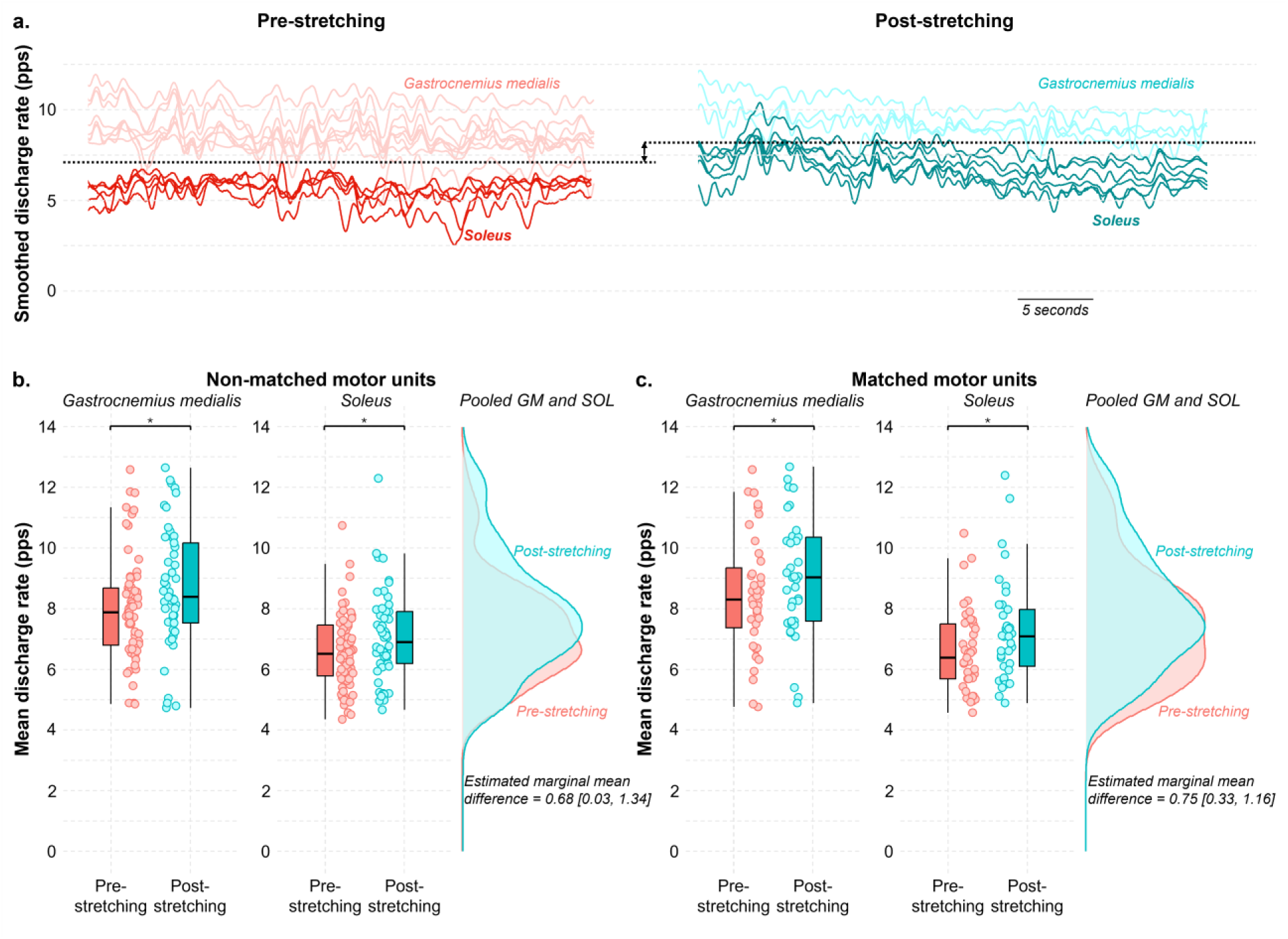
Motor unit discharge behavior before and after passive static stretching. (a) Representative examples of the smoothed instantaneous discharge rates of motor units identified from the gastrocnemius medialis (GM) and soleus (SOL) before (orange) and after (green) stretching. Group results show the mean discharge rate of all identified motor units (b) and motor units tracked between the pre- and post-stretching conditions (c). Boxplots show the distribution of motor unit mean discharge rates for the GM and SOL separately, whereas density plots represent motor units pooled across both muscles to illustrate the overall distribution within the triceps surae motor neuron pool. Estimated marginal mean differences are shown below density plots. Horizontal lines and boxes represent the median and interquartile range, respectively, and whiskers extend to the most extreme observations within 1.5 times the interquartile range. * p < 0.05 indicates a significant difference between conditions.

Owing to the reduction in MVC torque following stretching, the target torque during the post-stretching contractions corresponded to 11.46 ± 2.79% of the post-stretching MVC. After accounting for the predicted changes in mean discharge rate associated with this increase in relative contraction intensity, mean discharge rate remained significantly higher following stretching (LMM; main effect of condition; *F*(1, 20.91) = 8.03; *p* = 0.010; EMM difference = 0.66, 95% CI [0.17, 1.14] pps), with no significant condition × muscle interaction (*p* = 0.678). These results indicate that the increase in mean discharge rate following stretching exceeded that predicted from the increase in relative contraction intensity.

Owing to the limited number of tracked motor units available for coherence analysis within each muscle, tracked motor units from the gastrocnemius medialis and soleus were pooled to represent the triceps surae motor neuron pool (see *Methods*). Representative z-transformed coherence spectra before and after stretching are shown in **Figure 5a**. In the representative participant, coherence was reduced following stretching particularly within the α band. At the group level, average z-transformed coherence significantly decreased between pre- and post-stretching within the α band (paired t-test; n = 8; *p* = 0.021; Cohen’s *d_av_* = −1.19, 95% CI [−1.97, −0.41]; **Figure 5c**) and β band (paired t-test; n = 8; *p* = 0.013; Cohen’s *d_av_* = −1.24, 95% CI [−1.98, −0.50]; **Figure 5d**). Conversely, there were no significant changes within the δ band (paired t-test; n = 8; *p* = 0.079; Cohen’s *d_av_* = −1.07, 95% CI [−2.10, −0.05]; **Figure 5b**).

**Figure 5.**
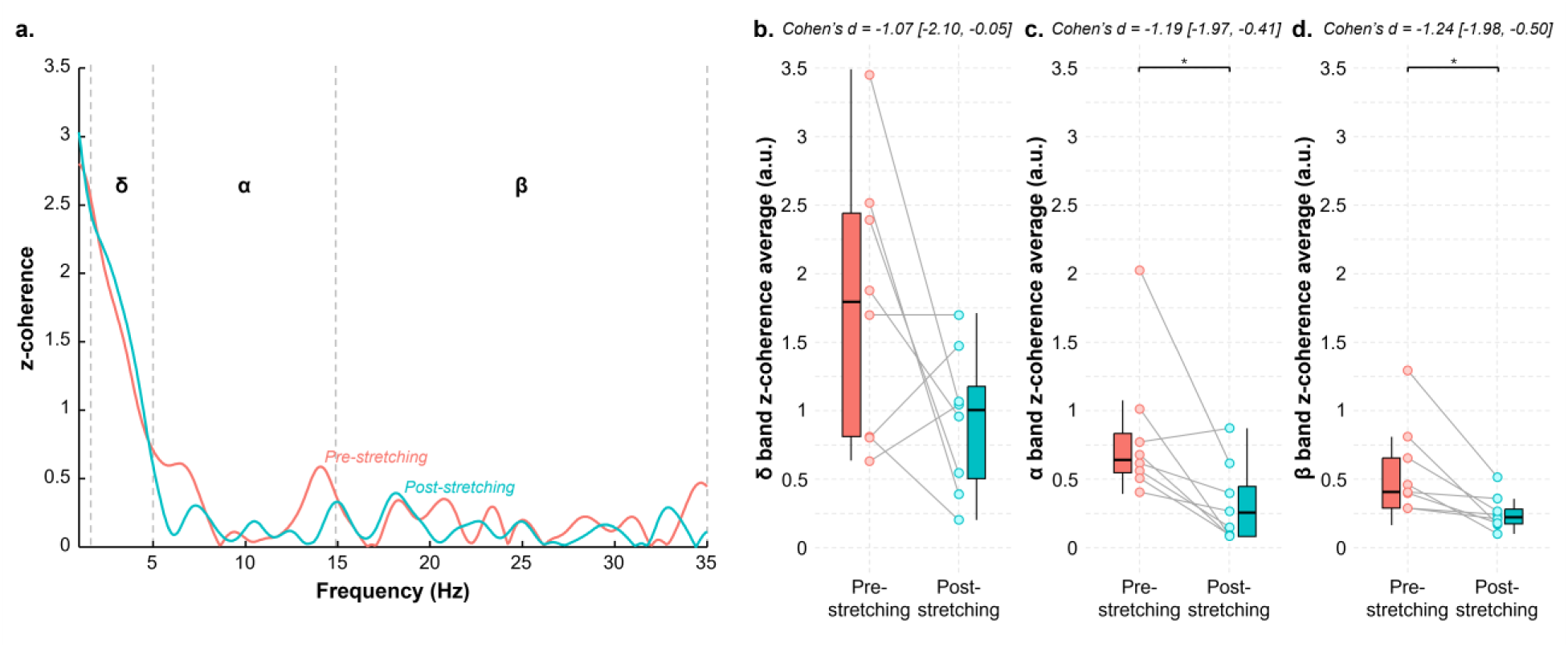
Common synaptic input to the triceps surae motor neuron pool before and after passive static stretching. (a) Representative z-transformed coherence spectra obtained from cumulative spike trains composed of motor units pooled across the gastrocnemius medialis and soleus before (orange) and after (green) stretching. Group results show the average z-transformed coherence within the δ (1–5 Hz; b), α (5–15 Hz; c), and β (15–35 Hz; d) frequency bands before and after stretching. Cohen’s dₐᵥ effect sizes and their 95% confidence intervals are shown above each comparison. Horizontal lines and boxes represent the median and interquartile range, respectively, and whiskers extend to the most extreme observations within 1.5 times the interquartile range. * p < 0.05 indicates a significant difference between conditions.

### Associations between functional and neural or mechanical properties following stretching

Repeated-measures correlation analyses revealed positive within-participant associations between peak MVC torque and Achilles tendon shear modulus (R = 0.69, 95% CI [0.22, 0.90], *p* = 0.009; **Figure 6a**), α band coherence (R = 0.79, 95% CI [0.27, 0.95], *p* = 0.011; **Figure 6b**), and β band coherence (R = 0.69, 95% CI [0.06, 0.93], *p* = 0.038; **Figure 6c**). No significant associations were observed between MVC torque and the remaining mechanical or neural variables. In addition, ankle ROM was inversely associated with both Achilles tendon shear modulus (R = −0.64, 95% CI [−0.88, −0.14], *p* = 0.018; **Figure 6d**) and gastrocnemius lateralis shear modulus (R = −0.61, 95% CI [−0.87, −0.09], *p* = 0.026; **Figure 6e**).

**Figure 6.**
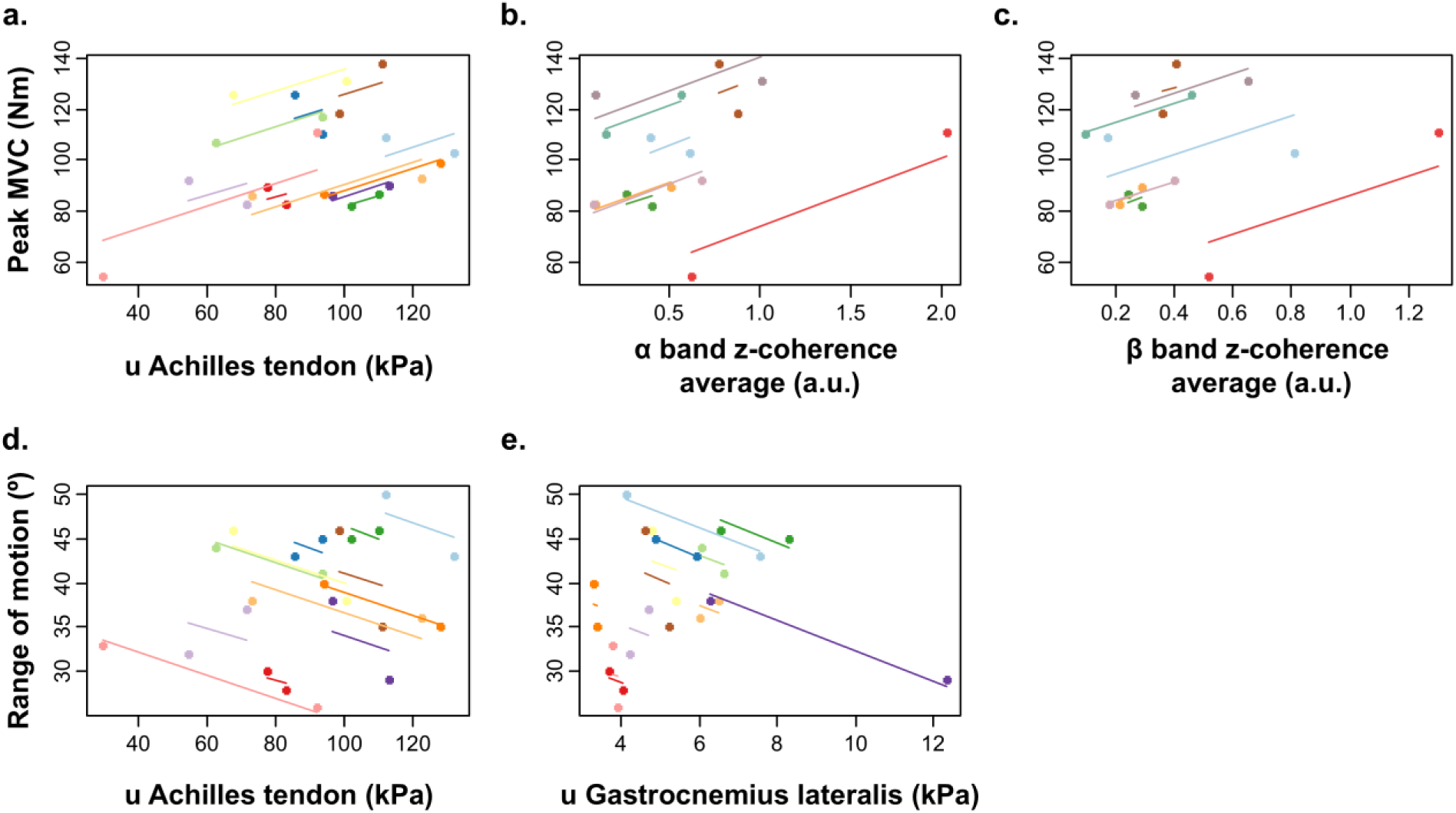
Within-participant associations between functional and neural or mechanical properties before and after passive static stretching. Repeated-measures correlations between peak maximal voluntary contraction (MVC) torque and Achilles tendon shear modulus (a), peak MVC torque and average α band z-transformed coherence (b), peak MVC torque and average β band z-transformed coherence (c), ankle range of motion (ROM) and Achilles tendon shear modulus (d), and ROM and gastrocnemius lateralis shear modulus (e). Each color represents an individual participant, with paired pre- and post-stretching observations shown for each participant. All displayed associations were statistically significant at a significance threshold of p < 0.05.

## DISCUSSION

The main purpose of this study was to investigate the mechanical and neural acute adaptations of the triceps surae following high-intensity passive static stretching and to determine how these adaptations relate to changes in maximal torque production and ankle ROM. Our results demonstrate that stretching reduced maximal plantarflexion torque and increased ankle ROM, accompanied by significant reductions in the shear modulus of both the gastrocnemius lateralis and Achilles tendon. At the neural level, motor unit mean discharge rate increased following stretching, including when the analysis was restricted to motor units tracked between conditions, whereas no significant changes in discharge rate variability were observed. Importantly, the increase in mean discharge rate remained significant after accounting for the predicted increase associated with the greater relative contraction intensity following stretching. Moreover, average z-transformed coherence was significantly reduced within the α and β frequency bands, whereas no significant change was observed within the δ band. Within-participant analyses revealed inverse associations between ankle ROM and both Achilles tendon and gastrocnemius lateralis shear modulus, as well as positive associations between MVC torque and Achilles tendon shear modulus and α and β band coherence. As discussed below, these results indicate that high-intensity static stretching induces concurrent adjustments in muscle-tendon mechanical properties, motor unit discharge behavior, and the oscillatory components of common synaptic input to spinal motor neurons. Such neural adjustments may contribute to maintaining force production under altered muscle-tendon mechanical conditions.

### Mechanical alterations following static stretching

One of the main findings of the present study was the reduction in shear modulus of both the gastrocnemius lateralis and Achilles tendon after the stretching protocol (**Figure 3**). Our stretching protocol was based on the study of Konrad et al. (2019), who investigated a high-intensity static stretching intervention and reported a reduction in gastrocnemius muscle stiffness, whereas Achilles tendon stiffness remained unchanged. Our findings partially agree with these observations, as gastrocnemius lateralis shear modulus was also reduced (**Figure 3b**), but extend them by demonstrating a significant reduction in Achilles tendon shear modulus following high-intensity stretching (**Figure 3c**). Methodological differences may partly explain the inconsistency in Achilles tendon findings. Konrad et al. (2019) estimated muscle and tendon mechanical properties from muscle-tendon junction displacement using ultrasound and dynamometry, whereas the present study used SSI elastography to obtain tissue-specific estimates of shear modulus. Estimates of tendon mechanical properties based on ultrasound tracking of tissue displacement can be influenced by methodological factors including the definition of tendon length, joint rotation and assumptions regarding force transmission (Seynnes et al., 2015).

Differences in stretching intensity, volume, and protocol may also contribute to the contrasting findings across studies (Fukaya et al., 2024). Previous studies using SSI elastography have reported reductions in muscle shear modulus following static stretching, with the magnitude of these changes depending on stretching intensity. Freitas et al. (2015) reported a significant reduction in muscle shear modulus only at 80% of maximal dorsiflexion ROM, while Kataura et al. (2017) demonstrated that stretching intensity affected changes in passive muscle-tendon stiffness. In the present study, the ankle was passively moved by the dynamometer to the maximally tolerable dorsiflexion position during each 60 s bout, potentially imposing a greater and more controlled mechanical stimulus on both muscular and tendinous tissues. Consequently, the prolonged static stretching (> 60 s) induced alterations in the viscoelastic behavior of the muscle-tendon unit, reducing passive resistance to elongation (Morse et al., 2008; Trajano; Nosaka; Blazevich, 2017; Konrad et al., 2019). This interpretation is in line with the substantially increased ankle ROM observed following stretching (**Figure 2c**), suggesting that alterations in the mechanical properties of the plantar flexor muscle-tendon unit may have contributed to the acute increase in joint ROM.

The reduction in maximal plantarflexion torque observed in the present study (**Figure 2a**) is also consistent with previous evidence demonstrating an acute force deficit following prolonged static stretching (Behm et al., 2016; Fowles; Sale; MacDougall, 2000; Kay; Blazevich, 2012). Importantly, this force deficit seems to be more pronounced with increasing stretching volume and intensity (Behm et al., 2021a; Kataura et al., 2017) and may be strongly influenced by peripheral mechanisms (Albarello et al., 2025). Specifically, high-volume but not low-volume stretching has been shown to reduce MVC, with peripheral twitch-related changes showing the strongest relationship with the force deficit (Albarello et al., 2025). The present findings complement this evidence by demonstrating that high-intensity stretching alters the mechanical properties of both muscular and tendinous tissues. As discussed below, these mechanical alterations occurred concomitantly with adjustments in motor unit discharge behavior and common synaptic input, providing further insight into the neuromechanical adaptations associated with the acute functional consequences of static stretching.

### Neural alterations following static stretching

A second important finding was the increase in motor unit mean discharge rate following stretching. This effect was observed when considering all identified motor units (**Figure 4b**) and remained significant when the analysis was restricted to motor units successfully tracked between the pre- and post-stretching conditions (**Figure 4c**). These findings are consistent with those of Mazzo et al. (2021), who reported an increase in plantar flexor motor unit discharge rate following repeated static stretching during a low-force isometric contraction. The authors proposed that this increase could represent an adjustment in neural output required to compensate for the altered force-generating properties of the muscle following stretching. The present results provide further support for this interpretation because reductions in muscle and tendon shear modulus occurred concomitantly with an increase in motor unit discharge rate.

Importantly, the increase in motor unit mean discharge rate observed in the present study could not be fully accounted for by the predicted increase associated with changes in relative contraction intensity. Because the target torque during the submaximal contractions was defined relative to the pre-stretching MVC, the reduction in maximal torque following stretching resulted, on average, in a greater relative contraction intensity during the post-stretching assessment. An increase in motor unit discharge rate could therefore be expected given the positive relationship between contraction intensity and discharge rate (Inglis et al., 2025). Nevertheless, after accounting for the expected increase in discharge rate based on muscle-specific estimates derived from our recent meta-regression (Inglis et al., 2025), mean discharge rate remained significantly higher following stretching. These findings suggest that the greater relative contraction intensity alone may not fully explain the magnitude of the adjustments in motor neuron output observed following stretching. Rather, additional adjustments in motor unit discharge behavior may be required to maintain the same absolute torque under altered muscle-tendon mechanical conditions. For example, alterations in muscle contractile properties and in the mechanical transmission of force from muscle fibers to the tendon may modify the relationship between motor unit discharge rate and external torque production, potentially requiring greater motor neuron output to achieve the same target torque.

The extent to which these adjustments in motor unit discharge behavior are associated with alterations in mechanical properties may, however, depend on the muscle investigated and on the neural parameter assessed. Trajano et al. (2020), for example, reported an increase in peak discharge rate of soleus motor units following a similar stretching protocol, whereas no significant change was observed in the gastrocnemius medialis. Direct comparison with the present findings is difficult because the authors assessed motor unit behavior during triangular contractions and focused on peak discharge rate rather than mean discharge rate during a sustained contraction. Nevertheless, they proposed that the muscle-specific response could partly reflect differences in the magnitude of stretch imposed on the soleus and gastrocnemius medialis. More recently, Hirono et al. (2025) reported an increase in rectus femoris motor unit discharge rate accompanied by a reduction in muscle stiffness following passive stretching of the quadriceps. However, discharge rate also increased after a control condition involving 5 min of rest, which the authors attributed to relaxation during the resting period. In addition, vastus lateralis discharge rate increased despite no detectable change in muscle stiffness, although joint ROM increased. Together, these findings suggest that stretching-induced acute adaptations in motor unit behavior are not necessarily proportional to local changes in muscle mechanical properties and may differ among the muscles exposed to the same stretching intervention.

Alterations in sensory feedback may additionally contribute to the increases in discharge rate following stretching. Muscle spindle discharge depends on the mechanical interaction between intrafusal fibers and the surrounding muscle, and changes in muscle compliance can modify the mechanical stimulus transmitted to the spindle (Budini et al., 2020; Proske; Morgan; Gregory, 1993). Previous studies have also shown transient alterations in stretch- and tendon-reflex responses during and immediately following static stretching (Guissard; Duchateau, 2006; Trajano; Nosaka; Blazevich, 2017). It is therefore plausible that the reductions in muscle-tendon shear modulus observed here altered proprioceptive feedback to the motor neuron pool. If afferent excitatory input were reduced, greater excitation from other sources could be required to produce the same target torque, potentially contributing to the higher motor unit discharge rates. Nevertheless, this mechanism remains speculative because neither muscle spindle activity nor reflex excitability was directly assessed in the present study.

Beyond the discharge behavior of individual motor units, we investigated whether stretching altered common synaptic inputs to the triceps surae motor neuron pool. Average z-transformed coherence was significantly reduced following stretching within the α and β frequency bands, whereas no significant change was observed within the δ band (**Figure 5**). These findings indicate that high-intensity static stretching alters the oscillatory structure of common synaptic input to spinal motor neurons. The reduction in α band coherence is particularly relevant in this context because oscillations within approximately 5–15 Hz are strongly influenced by sensorimotor feedback and the resonant behavior of the proprioceptive loop (Christakos; Papadimitriou; Erimaki, 2006; Laine; Yavuz; Farina, 2014; Lippold, 1971, 1970). Previous work from our group demonstrated that changing tibialis anterior muscle length from shorter to longer reduced α band oscillations in common synaptic input, with experimental and simulation results suggesting that changes in muscle contractile properties can modify the behavior of the Ia afferent feedback loop (Cabral et al., 2024b). Importantly, that study demonstrated that changes in motor unit twitch duration altered the muscle’s low-pass filtering characteristics and, consequently, the behavior of the proprioceptive feedback loop. Similar reductions in α band common input have more recently been reported when the triceps surae operates at longer muscle lengths (Yu; Levine; Pons, 2025). Unlike these previous studies, motor unit recordings in the present study were obtained at the same joint angle before and after stretching. Thus, the reduction in α band coherence may reflect persistent alterations in the mechanical and contractile state of the muscle-tendon unit induced by stretching, rather than differences in joint configuration during the contractions. As discussed previously, increased muscle and tendon compliance can modify the mechanical transmission involved in spindle activation (Budini et al., 2020; Guissard; Duchateau, 2006; Proske; Morgan; Gregory, 1993; Trajano; Nosaka; Blazevich, 2017) and thereby alter the gain of afferent feedback. A reduction in the gain of the proprioceptive feedback loop may therefore have contributed to the reduction in α band coherence observed following static stretching.

The concomitant reduction in β band coherence suggests that the alterations in common synaptic input following stretching may not be restricted to proprioceptive feedback but could also involve changes in descending or spinally mediated inputs contributing to β band oscillations (Dai et al., 2017; Glories et al., 2021). Although β band coherence is commonly associated with corticospinal drive, it should not be interpreted as a direct or exclusive marker of cortical input. Indeed, Glories et al. (2021) demonstrated that β band corticomuscular coherence can be modulated at the spinal level during lengthening contractions, indicating that changes in β band coupling may arise from alterations in the transmission or integration of descending inputs within spinal circuits rather than solely from changes in cortical output. Therefore, the reduction in β band coherence observed in the present study could reflect modifications in the way descending inputs are transmitted to, or processed by, the motor neuron pool following stretching. Interestingly, the reductions in α and β band coherence occurred concomitantly with an increase in motor unit mean discharge rate, highlighting that adjustments in the average discharge output of spinal motor neurons are not necessarily accompanied by changes in the same direction in the oscillatory components of their common synaptic input. Together, these findings suggest that static stretching modifies not only the discharge behavior of individual motor units but also the common synaptic inputs shared among them.

### Associations between functional, mechanical and neural alterations

The combined assessment of functional, mechanical and neural properties allowed us to further explore how their alterations covary within individuals before and after stretching. Peak MVC torque was positively associated with Achilles tendon shear modulus, indicating that decreases in tendon shear modulus were accompanied by decreases in maximal plantarflexion torque (**Figure 6a**). This finding supports a potential link between the mechanical state of the tendon and maximal torque production following stretching. A more compliant tendon may modify the transmission of muscle force and alter the relationship between muscle fiber shortening and external torque production. Moreover, positive associations were observed between MVC torque and both α and β band coherence, with reductions in maximal torque accompanied by reductions in the oscillatory components of common synaptic input within these frequency bands (**Figure 6b-c**). These findings suggest that neural acute adaptations are associated with the altered force-generating state following stretching (Trajano et al., 2013). Nevertheless, because coherence was assessed during low-force contractions, these associations do not necessarily reflect alterations in common synaptic input during maximal torque production.

The mechanical associations with ankle ROM were particularly consistent, with ROM being inversely associated with both Achilles tendon and gastrocnemius lateralis shear modulus (**Figure 6d-e**). These results support the interpretation that the acute increase in ROM following stretching is at least partly related to alterations in the mechanical properties of the muscle-tendon unit rather than representing an isolated change in stretch tolerance. Although stretch tolerance may contribute importantly to acute increases in ROM (Behm et al., 2021b), the present findings provide direct evidence that tissue-level mechanical acute adaptations occurred concurrently with the functional improvement in flexibility. Collectively, the correlation results further highlight the interplay between mechanical and neural acute adaptations following high-intensity static stretching, with alterations in muscle-tendon mechanical properties being associated with both maximal torque production and ankle ROM, whereas alterations in the oscillatory components of common synaptic input were associated with maximal torque production.

### Methodological considerations and limitations

Several methodological considerations should be acknowledged. First, the significant increase in ankle ROM together with the reduction in MVC torque demonstrates that the stretching protocol was sufficient to induce the expected functional acute adaptations. These responses are important for interpreting the mechanical and neural results because they confirm that the intervention produced a meaningful alteration in plantar flexor function rather than merely exposing the participants to passive dorsiflexion. Second, HDsEMG decomposition yielded a relatively modest number of motor units from the gastrocnemius medialis and soleus compared with some previous investigations of the plantar flexors (Gerzevic; Glaser, 2016; Hamard et al., 2023; Mazzo et al., 2021). Differences in electrode configuration likely contributed to this result, as the present study used 32-channel grids, whereas several previous studies used grids with a greater number of electrodes. Increasing the number and spatial density of EMG channels can improve the number of motor units accessible to decomposition (Caillet et al., 2023). Nevertheless, the significant increase in mean discharge rate was reproduced when the analysis was restricted to motor units tracked between conditions, strengthening the conclusion that this response represented a genuine within motor unit adaptation rather than an effect of differences in sampled motor unit populations. The discharge rates observed were also within the range expected for the gastrocnemius and soleus during low-force contractions (Inglis et al., 2025).

Although the increase in motor unit mean discharge rate remained significant after accounting for the increase predicted from changes in relative contraction intensity, the muscle-specific estimates used in this analysis were derived from a meta-regression encompassing a broader range of contraction intensities (Inglis et al., 2025). These estimates may not necessarily reflect the relationship between contraction intensity and discharge rate following an intervention that modifies muscle-tendon mechanical properties. Moreover, the uncertainty associated with the meta-regression estimates was not incorporated into the analysis. Thus, although this complementary analysis suggests that the greater relative contraction intensity alone may not fully account for the observed increase in discharge rate, the magnitude of this additional adjustment should be interpreted in light of these assumptions.

A limitation of the current study concerns the spatial correspondence between the neural and mechanical assessments. HDsEMG was recorded from the gastrocnemius medialis and soleus, whereas muscle shear modulus was assessed in the gastrocnemius lateralis. The simultaneous acquisition of HDsEMG and shear-wave elastography from the same region remains technically challenging because both methods require access to the same skin surface. Consequently, the present design does not permit direct muscle-specific associations between mechanical properties and motor unit behavior. Future technological developments and validation studies, as recently done with concurrent HDsEMG and ultrasonography recordings (Botter et al., 2013; Carbonaro et al., 2022; Martinez-Valdes et al., 2022), may provide more direct insight into the interaction between local muscle mechanical properties and spinal motor neuron control. The relatively modest number of tracked motor units also limited the coherence analysis to eight participants and required motor units from the gastrocnemius medialis and soleus to be pooled. Consequently, although significant reductions in α and β band coherence were observed following stretching, the present results do not allow us to determine whether the alterations in common synaptic input differed between muscles. Finally, the present study included exclusively young women, limiting the generalizability of the findings to men. Although sex-related differences in muscle-tendon mechanical properties (Chino; Takahashi, 2016; Zhang et al., 2024) and motor unit discharge behavior (Inglis; Gabriel, 2020; Jenz et al., 2023) have been previously reported, whether sex consistently moderates acute neuromechanical responses to static stretching remains unclear. Future studies, including both sexes, will be necessary to determine the generalizability of the present findings.

### Perspective

High-intensity static stretching is commonly used to increase joint range of motion, although its acute effects on maximal force production may be relevant when stretching is performed before activities requiring high levels of muscle force (Behm et al., 2016; Kay; Blazevich, 2012). The present findings extend previous observations of mechanical and neural adaptations following stretching by demonstrating concurrent reductions in muscle and tendon shear modulus, increases in motor unit discharge rate, and reductions in the oscillatory components of common synaptic input. Importantly, increases in discharge rate exceeded those predicted from changes in relative contraction intensity, suggesting that maintaining the same absolute force following stretching may require additional adjustments in motor neuron output. These findings highlight the importance of considering not only the mechanical consequences of stretching but also how the nervous system adjusts to an altered muscle-tendon mechanical state. Future investigations should determine whether these adaptations influence motor performance during more functional tasks and how their magnitude and time course depend on stretching intensity and duration.

## ACKNOWLEDGMENTS

This study was supported by Fundação de Amparo à Pesquisa do Estado do Rio de Janeiro (FAPERJ), Conselho Nacional de Desenvolvimento Científico e Tecnológico (CNPq), and Coordenação de Aperfeiçoamento de Pessoal de Nível Superior (CAPES).

## AUTHOR CONTRIBUTIONS

Conceptualization: H.V.C., M.C.A.B., L.F.O.; Methodology: H.V.C., M.C.A.B., L.F.O.; Formal analysis: A.B.B.C., H.V.C., M.C.A.B., F.N.; Investigation: M.C.A.B.; Resources: L.F.O.; Visualization: A.B.B.C., F.N., H.V.C.; Writing - original draft: A.B.B.C., H.V.C., M.C.A.B, L.F.O.; Writing - review & editing: A.B.B.C., H.V.C., M.C.A.B., F.N., L.F.O.; Project administration: L.F.O.

