## Supplementary material for "High-intensity static stretching induces concurrent adaptations in neural drive and muscle-tendon mechanical properties": 1.stats_functional_mec_finalpaper.R

```
# Set the directory containing the data
library("rstudioapi") # Load rstudioapi package
setwd(dirname(getActiveDocumentContext()$path)) # Set Working Directory to Source File Location

rm(list = ls())

##### Install required packages (typical packages I use) ##### 
if(!require(pacman)) install.packages("pacman") # this verify if pacman is installed, if not install it
pacman::p_load(plyr,ggpubr,rstatix,janitor,ggplot2,RColorBrewer,tidyverse,
               lmerTest,broom,gt,patchwork,arm,vtable,ggridges,emmeans,rmcorr,
               MOTE,effsize,effectsize) # upload and set in the library all the packages into brackets


#### Read the data ####
df_mechanical = read.csv("dataframe_mechanical_functional_final.csv") %>% 
  clean_names() # read data and adjust column titles
df_mechanical$participant = as.factor(df_mechanical$participant)
df_mechanical$condition = as.factor(df_mechanical$condition)

### Analyze mi (ssi) and force across time ####
p1 = ggplot(data = df_mechanical) +
  geom_point(aes(x = condition, y = mvc, colour = as.factor(condition)),size=3) + 
  geom_line(aes(x = condition, y = mvc, group = participant), colour = 'gray') + 
  geom_boxplot(aes(x = condition, y = mvc, fill = condition),width = 0.2, alpha = 0) +
  labs(x = "Trials", y = "MVC (Nm)") +
  scale_x_discrete(labels = c("Pre", "Post"))+
  ylim(c(0, 150)) +
  theme_minimal() +
  theme(legend.position = "none", axis.text = element_text(size = 16), title = element_text(size = 14),
        plot.title = element_text(hjust = 0.5),axis.title = element_text(size = 18))
p2 = ggplot(data = df_mechanical) +
  geom_point(aes(x = condition, y = force_cov, colour = as.factor(condition)),size=3) + 
  geom_line(aes(x = condition, y = force_cov, group = participant), colour = 'gray') + 
  geom_boxplot(aes(x = condition, y = force_cov, fill = condition),width = 0.2, alpha = 0) +
  labs(x = "Trials", y = "Torque CoV (a.u.)") + 
  scale_x_discrete(labels = c("Pre", "Post"))+
  ylim(c(0, 10)) +
  theme_minimal() +
  theme(legend.position = "none", axis.text = element_text(size = 16), title = element_text(size = 14),
        plot.title = element_text(hjust = 0.5),axis.title = element_text(size = 18))
p3 = ggplot(data = df_mechanical) +
  geom_point(aes(x = condition, y = rom, colour = as.factor(condition)),size=3) + 
  geom_line(aes(x = condition, y = rom, group = participant), colour = 'gray') + 
  geom_boxplot(aes(x = condition, y = rom, fill = condition),width = 0.2, alpha = 0) +
  labs(x = "Trials", y = "Range of motion (º)") +
  scale_x_discrete(labels = c("Pre", "Post"))+
  ylim(c(0, 50)) +
  theme_minimal() +
  theme(legend.position = "none", axis.text = element_text(size = 16), title = element_text(size = 14),
        plot.title = element_text(hjust = 0.5),axis.title = element_text(size = 18))
p4 = ggplot(data = df_mechanical) +
  geom_point(aes(x = condition, y = mi_gl, colour = as.factor(condition)),size=3) + 
  geom_line(aes(x = condition, y = mi_gl, group = participant), colour = 'gray') + 
  geom_boxplot(aes(x = condition, y = mi_gl, fill = condition),width = 0.2, alpha = 0) +
  labs(x = "Trials", y = "u GL (kPa)") + 
  scale_x_discrete(labels = c("Pre", "Post"))+
  ylim(c(0, 13)) +
  theme_minimal() +
  theme(legend.position = "none", axis.text = element_text(size = 16), title = element_text(size = 14),
        plot.title = element_text(hjust = 0.5),axis.title = element_text(size = 18))
p5 = ggplot(data = df_mechanical) +
  geom_point(aes(x = condition, y = mi_tendon, colour = as.factor(condition)),size=3) + 
  geom_line(aes(x = condition, y = mi_tendon, group = participant), colour = 'gray') + 
  geom_boxplot(aes(x = condition, y = mi_tendon, fill = condition),width = 0.2, alpha = 0) +
  labs(x = "Trials", y = "u Achilles tendon (kPa)") +
  scale_x_discrete(labels = c("Pre", "Post"))+
  ylim(c(0, 150)) +
  theme_minimal() +
  theme(legend.position = "none", axis.text = element_text(size = 16), title = element_text(size = 14),
        plot.title = element_text(hjust = 0.5),axis.title = element_text(size = 18))
ggarrange(p1,p2,p3,ncol = 3,nrow = 1)
ggarrange(p4,p5,ncol = 3,nrow = 1)

##### FUNCTIONAL #####
diff1 <- df_mechanical %>%
  dplyr::select(participant, condition, mvc) %>%
  pivot_wider(
    names_from = condition,
    values_from = mvc
  ) %>%
  mutate(diff = after - before)
hist(diff1$diff)
qqnorm(diff1$diff)
qqline(diff1$diff)
shapiro.test(diff1$diff)
mvcw = wilcox.test(df_mechanical$mvc[df_mechanical$condition=="before"],
                   df_mechanical$mvc[df_mechanical$condition=="after"],paired = TRUE)
rm_d(df_mechanical$mvc[df_mechanical$condition=="after"],
     df_mechanical$mvc[df_mechanical$condition=="before"],
     method = "av", adjust = FALSE)

diff1 <- df_mechanical %>%
  dplyr::select(participant, condition, rom) %>%
  pivot_wider(
    names_from = condition,
    values_from = rom
  ) %>%
  mutate(diff = after - before)
hist(diff1$diff)
qqnorm(diff1$diff)
qqline(diff1$diff)
shapiro.test(diff1$diff)
romw = t.test(df_mechanical$rom[df_mechanical$condition=='before'& df_mechanical$participant!='ID10'],
              df_mechanical$rom[df_mechanical$condition=='after'&df_mechanical$participant!='ID10'],paired = TRUE)
rm_d(df_mechanical$rom[df_mechanical$condition=='after' & df_mechanical$participant!='ID10'],
     df_mechanical$rom[df_mechanical$condition=='before' & df_mechanical$participant!='ID10'],
     method = "av", adjust = FALSE)

diff1 <- df_mechanical %>%
  dplyr::select(participant, condition, force_cov) %>%
  pivot_wider(
    names_from = condition,
    values_from = force_cov
  ) %>%
  mutate(diff = after - before)
hist(diff1$diff)
qqnorm(diff1$diff)
qqline(diff1$diff)
shapiro.test(diff1$diff)
covw = wilcox.test(df_mechanical$force_cov[df_mechanical$condition=="before"],
                   df_mechanical$force_cov[df_mechanical$condition=="after"],paired = TRUE)
rm_d(df_mechanical$force_cov[df_mechanical$condition=="after"],
     df_mechanical$force_cov[df_mechanical$condition=="before"],
     method = "av", adjust = FALSE)

##### MECHANICAL #####
diff1 <- df_mechanical %>%
  dplyr::select(participant, condition, mi_gl) %>%
  pivot_wider(
    names_from = condition,
    values_from = mi_gl
  ) %>%
  mutate(diff = after - before)
hist(diff1$diff)
qqnorm(diff1$diff)
qqline(diff1$diff)
shapiro.test(diff1$diff)
glw = wilcox.test(df_mechanical$mi_gl[df_mechanical$condition=="before"],
                  df_mechanical$mi_gl[df_mechanical$condition=="after"],paired = TRUE)
rm_d(df_mechanical$mi_gl[df_mechanical$condition=='after' & df_mechanical$participant!='ID10'],
        df_mechanical$mi_gl[df_mechanical$condition=='before' & df_mechanical$participant!='ID10'],
     method = "av", adjust = FALSE)

diff1 <- df_mechanical %>%
  dplyr::select(participant, condition, mi_tendon) %>%
  pivot_wider(
    names_from = condition,
    values_from = mi_tendon
  ) %>%
  mutate(diff = after - before)
hist(diff1$diff)
qqnorm(diff1$diff)
qqline(diff1$diff)
shapiro.test(diff1$diff)
tcw = t.test(df_mechanical$mi_tendon[df_mechanical$condition=="before"],
                  df_mechanical$mi_tendon[df_mechanical$condition=="after"],paired = TRUE)
rm_d(df_mechanical$mi_tendon[df_mechanical$condition=='after' & df_mechanical$participant!='ID10'],
        df_mechanical$mi_tendon[df_mechanical$condition=='before' & df_mechanical$participant!='ID10'],
     method = "av", adjust = FALSE)
```
