## Supplementary material for "High-intensity static stretching induces concurrent adaptations in neural drive and muscle-tendon mechanical properties": 2.stats_mu_finalpaper.R

```
# Set the directory containing the data
library("rstudioapi") # Load rstudioapi package
setwd(dirname(getActiveDocumentContext()$path)) # Set Working Directory to Source File Location

rm(list = ls())

##### Install required packages (typical packages I use) ##### 
if(!require(pacman)) install.packages("pacman") # this verify if pacman is installed, if not install it
pacman::p_load(plyr,ggpubr,rstatix,janitor,ggplot2,RColorBrewer,tidyverse,
               lmerTest,broom,gt,patchwork,arm,vtable,ggridges,emmeans,
               rmcorr,MOTE,readxl) # upload and set in the library all the packages into brackets

##### READ THE DATA #####
df_unmatched_mu = read.csv("dataframe_unmatched_motorunits_final.csv") %>% 
  clean_names() # read data and adjust column titles
df_unmatched_mu = 
  df_unmatched_mu %>%
  mutate(
    participant = factor(participant),
    condition = factor(condition,levels = c("before", "after")),
    muscle = factor(muscle,levels = c("gm", "sol")),
    # Numeric coding for participant-specific slopes
    post = as.numeric(condition == "after")) %>%
  # Include only accepted motor units
  filter(ok == "y")

df_matched_mu = read.csv("dataframe_matched_motorunits_final.csv") %>% 
  clean_names() # read data and adjust column titles
df_matched_mu = 
  df_matched_mu %>%
  mutate(
    participant = factor(participant),
    condition = factor(condition,levels = c("before", "after")),
    muscle = factor(muscle,levels = c("gm", "sol")),
    # Numeric coding for participant-specific slopes
    post = as.numeric(condition == "after")) %>%
  # Include only accepted motor units
  filter(ok == "y")
df_matched_mu <- df_matched_mu %>%
  mutate(unit_id = interaction(participant,muscle,mu,drop = TRUE))

# ==========================================
# 1. UNMATCHED MOTOR UNITS (ALL IDENTIFIED)
# ==========================================
mu_counts_unmatched <- df_unmatched_mu %>%
  count(participant, muscle, condition, name = "n_mu") %>%
  complete(
    participant = unique(df_unmatched_mu$participant),
    muscle = c("gm", "sol"),
    condition = c("before", "after"),
    fill = list(n_mu = 0)
  )

# ==========================================
# 2. TRACKED MOTOR UNITS
# ==========================================
mu_counts_matched <- df_matched_mu %>%
  distinct(participant, muscle, condition, unit_id) %>%
  count(participant, muscle, condition, name = "n_mu") %>%
  complete(
    participant = unique(df_matched_mu$participant),
    muscle = c("gm", "sol"),
    condition = c("before", "after"),
    fill = list(n_mu = 0)
  )

# ==========================================
# 3. MEAN ± SD ACROSS PARTICIPANTS
# ==========================================
mu_summary <- bind_rows(
  mu_counts_unmatched %>% mutate(dataset = "Unmatched"),
  mu_counts_matched %>% mutate(dataset = "Tracked")
) %>%
  group_by(dataset, muscle, condition) %>%
  summarise(
    n_participants = n(),
    mean_mu = mean(n_mu),
    sd_mu = sd(n_mu),
    .groups = "drop"
  ) %>%
  mutate(
    mean_sd = sprintf("%.0f ± %.0f", mean_mu, sd_mu)
  ) %>%
  arrange(dataset, muscle, condition)

# Display results
print(mu_summary)

# ==========================================
# LINEAR MIXED EFFECT MODELS - NON-TRACKED UNITS - MDR
# ==========================================
fit_lmm1 <- lmer(
  mdr ~ condition * muscle +
    (1 | participant) +
    (1 + post || participant:muscle),
  data = df_unmatched_mu,
  REML = TRUE
)
anova(fit_lmm1, ddf="Kenward-Roger")
emms1 =  emmeans(fit_lmm1, "condition")
pairs(emms1, adjust = "tukey")
confint(pairs(emms1, adjust = "tukey"))

# ==========================================
# LINEAR MIXED EFFECT MODELS - NON-TRACKED UNITS - ISICOV
# ==========================================
fit_lmm2 <- lmer(
  isicov ~ condition * muscle +
    (1 | participant) +
    (0 + post | participant:muscle),
  data = df_unmatched_mu,
  REML = TRUE
)
anova(fit_lmm2, ddf="Kenward-Roger")
emms2 =  emmeans(fit_lmm2, "condition")
pairs(emms2, adjust = "tukey")
confint(pairs(emms2, adjust = "tukey"))

# ==========================================
# LINEAR MIXED EFFECT MODELS - TRACKED UNITS - MDR
# ==========================================
fit_lmm3 <- lmer(
  mdr ~ condition * muscle +
    (1 | participant) +
    (1 + post || participant:muscle) +
    (1 | unit_id),
  data = df_matched_mu,
  REML = TRUE
)
anova(fit_lmm3, ddf="Kenward-Roger")
emms3 =  emmeans(fit_lmm3, "condition")
pairs(emms3, adjust = "tukey")
confint(pairs(emms3, adjust = "tukey"))

# ==========================================
# LINEAR MIXED EFFECT MODELS - TRACKED UNITS - ISICOV
# ==========================================
fit_lmm4 <- lmer(
  isicov ~ condition * muscle +
    (1 | participant) +
    (0 + post | participant:muscle) +
    (1 | unit_id),
  data = df_matched_mu,
  REML = TRUE
)
anova(fit_lmm4, ddf="Kenward-Roger")
emms4 =  emmeans(fit_lmm4, "condition")
pairs(emms4, adjust = "tukey")
confint(pairs(emms4, adjust = "tukey"))

# ==========================================
# PLOTTING FIGURES
# ==========================================
p3 = ggplot(data = subset(df_unmatched_mu,muscle == 'gm')) +
    geom_boxplot(aes(x = condition,y = mdr),color = "black",
               width = 0.5, outlier.alpha = 0.2,outlier.size = 0) +
    geom_jitter(aes(x = condition,y = mdr,color = condition),size = 3,
              width = 0.1) + coord_cartesian(ylim = c(0,14)) +
  labs(x = "Trials", y = "Mean discharge rate (pps)") +
  theme_minimal() + theme(legend.position = "none",axis.text = element_text(size = 16),
                            plot.title = element_text(size = 16, hjust = 0.5),
                            axis.title = element_text(size = 16))+
  scale_y_continuous(breaks = seq(0, 14, by = 2))+
  scale_x_discrete(labels = c("Pre", "Post"))

p4 = ggplot(data = subset(df_unmatched_mu,muscle == 'sol')) +
  geom_boxplot(aes(x = condition,y = mdr),color = "black",
               width = 0.5, outlier.alpha = 0.2,outlier.size = 0) +
  geom_jitter(aes(x = condition,y = mdr,color = condition),size = 3,
              width = 0.1) + coord_cartesian(ylim = c(0,14)) +
  labs(x = "Trials", y = "Mean discharge rate (pps)") +
  theme_minimal() + theme(legend.position = "none",axis.text = element_text(size = 16),
                          plot.title = element_text(size = 16, hjust = 0.5),
                          axis.title = element_text(size = 16))+
  scale_y_continuous(breaks = seq(0, 14, by = 2))+
  scale_x_discrete(labels = c("Pre", "Post"))

p5 = ggplot(data = df_unmatched_mu) +
  geom_density(aes(y = mdr),fill = 'gray', color = "black", alpha = 0.5) + 
  theme_minimal() + theme(legend.position = "none",axis.text = element_text(size = 16),
                          plot.title = element_text(size = 16, hjust = 0.5),
                          axis.title = element_text(size = 16))+
  scale_y_continuous(breaks = seq(0, 14, by = 2), limits = c(0, 14))+
  facet_wrap(~condition,nrow=1,ncol=2)

ggarrange(p3,p4,p5,ncol = 3,nrow = 1)

p6 = ggplot(data = subset(df_matched_mu,muscle == 'gm')) +
  geom_boxplot(aes(x = condition,y = mdr),color = "black",
               width = 0.5, outlier.alpha = 0.2,outlier.size = 0) +
  geom_jitter(aes(x = condition,y = mdr,color = condition),size = 3,
              width = 0.1) + coord_cartesian(ylim = c(0,14)) +
  labs(x = "Trials", y = "Mean discharge rate (pps)") +
  theme_minimal() + theme(legend.position = "none",axis.text = element_text(size = 16),
                          plot.title = element_text(size = 16, hjust = 0.5),
                          axis.title = element_text(size = 16))+
  scale_y_continuous(breaks = seq(0, 14, by = 2))+
  scale_x_discrete(labels = c("Pre", "Post"))

p7 = ggplot(data = subset(df_matched_mu,muscle == 'sol')) +
  geom_boxplot(aes(x = condition,y = mdr),color = "black",
               width = 0.5, outlier.alpha = 0.2,outlier.size = 0) +
  geom_jitter(aes(x = condition,y = mdr,color = condition),size = 3,
              width = 0.1) + coord_cartesian(ylim = c(0,14)) +
  labs(x = "Trials", y = "Mean discharge rate (pps)") +
  theme_minimal() + theme(legend.position = "none",axis.text = element_text(size = 16),
                          plot.title = element_text(size = 16, hjust = 0.5),
                          axis.title = element_text(size = 16))+
  scale_y_continuous(breaks = seq(0, 14, by = 2))+
  scale_x_discrete(labels = c("Pre", "Post"))

p8 = ggplot(data = df_matched_mu) +
  geom_density(aes(y = mdr),fill = 'gray', color = "black", alpha = 0.5) + 
  theme_minimal() + theme(legend.position = "none",axis.text = element_text(size = 16),
                          plot.title = element_text(size = 16, hjust = 0.5),
                          axis.title = element_text(size = 16))+
  scale_y_continuous(breaks = seq(0, 14, by = 2), limits = c(0, 14))+
  facet_wrap(~condition,nrow=1,ncol=2)

ggarrange(p6,p7,p8,ncol = 3,nrow = 1)
```
