## Supplementary material for "High-intensity static stretching induces concurrent adaptations in neural drive and muscle-tendon mechanical properties": 3.stats_coherence_correlations_finalpaper.R

```
# Set the directory containing the data
library("rstudioapi") # Load rstudioapi package
setwd(dirname(getActiveDocumentContext()$path)) # Set Working Directory to Source File Location

rm(list = ls())

##### Install required packages (typical packages I use) ##### 
if(!require(pacman)) install.packages("pacman") # this verify if pacman is installed, if not install it
pacman::p_load(plyr,ggpubr,rstatix,janitor,ggplot2,RColorBrewer,tidyverse,
               lmerTest,broom,gt,patchwork,arm,vtable,ggridges,emmeans,rmcorr,
               MOTE,survival,coin,effsize,effectsize) # upload and set in the library all the packages into brackets

#### Read the data ####
df_correlation = read.csv("dataframe_coherence_correlation_final.csv") %>% 
  clean_names() # read data and adjust column titles  
df_correlation = 
  df_correlation %>%
  mutate(
    name = factor(participant),
    condition = factor(condition,levels = c("before", "after")),
    musc = factor(muscle,levels = "ts"),
    # Numeric coding for participant-specific slopes
    post = as.numeric(condition == "after"))

##### PLOT RESULTS #####
p1 = ggplot(data = df_correlation) +
  geom_point(aes(x = condition, y = zmeand, colour = as.factor(condition)),size=3) + 
  geom_line(aes(x = condition, y = zmeand, group = name), colour = 'gray') + 
  #scale_color_manual(values=c("#E34034", "#56B4E9")) +
  geom_boxplot(aes(x = condition, y = zmeand, fill = condition),width = 0.2, alpha = 0) +
  labs(x = "Trials", y = expression(paste(delta, ' band z-coherence (a.u.)'))) +
  scale_x_discrete(labels = c("Pre", "Post"))+
  ylim(c(0, 3.5)) +
  theme_minimal() +
  theme(legend.position = "none", axis.text = element_text(size = 14), title = element_text(size = 14),
        plot.title = element_text(hjust = 0.5),axis.title = element_text(size = 18))

p2 = ggplot(data = df_correlation) +
  geom_point(aes(x = condition, y = zmeana, colour = as.factor(condition)),size=3) + 
  geom_line(aes(x = condition, y = zmeana, group = name), colour = 'gray') + 
  #scale_color_manual(values=c("#E34034", "#56B4E9")) +
  geom_boxplot(aes(x = condition, y = zmeana, fill = condition),width = 0.2, alpha = 0) +
  labs(x = "Trials", y = expression(paste(alpha, ' band z-coherence (a.u.)'))) + 
  scale_x_discrete(labels = c("Pre", "Post"))+
  ylim(c(0, 3.5)) +
  theme_minimal() +
  theme(legend.position = "none", axis.text = element_text(size = 14), title = element_text(size = 14),
        plot.title = element_text(hjust = 0.5),axis.title = element_text(size = 18))

p3 = ggplot(data = df_correlation) +
  geom_point(aes(x = condition, y = zmeanb, colour = as.factor(condition)),size=3) + 
  geom_line(aes(x = condition, y = zmeanb, group = name), colour = 'gray') + 
  #scale_color_manual(values=c("#E34034", "#56B4E9")) +
  geom_boxplot(aes(x = condition, y = zmeanb, fill = condition),width = 0.2, alpha = 0) +
  labs(x = "Trials", y = expression(paste(beta, ' band z-coherence (a.u.)'))) +
  scale_x_discrete(labels = c("Pre", "Post"))+
  ylim(c(0, 3.5)) +
  theme_minimal() +
  theme(legend.position = "none", axis.text = element_text(size = 14), title = element_text(size = 14),
        plot.title = element_text(hjust = 0.5),axis.title = element_text(size = 18))
ggarrange(p1,p2,p3, ncol = 3,nrow = 1)

# ==========================================
# STATS COHERENCE ANALYSIS
# ==========================================

# Function for paired coherence analysis
analyse_coherence <- function(df, variable, band) {
  
  # Explicitly pair observations by participant
  
  df_wide <- df %>%
    dplyr::select(
      participant,
      condition,
      all_of(variable)
    ) %>%
    pivot_wider(
      names_from = condition,
      values_from = all_of(variable)
    ) %>%
    filter(
      is.finite(before),
      is.finite(after)
    ) %>%
    mutate(diff = after - before)
  
  # Normality of paired differences
  
  normality <- shapiro.test(df_wide$diff)
  
  # Paired t-test: post minus pre
  
  test <- t.test(
    df_wide$after,
    df_wide$before,
    paired = TRUE,
    conf.level = 0.95
  )
  
  # Paired standardized effect size
  
  es <- effectsize::rm_d(
    df_wide$after,
    df_wide$before,
    method = "av",
    adjust = FALSE,
    ci = 0.95
  )
  
  # Summarise results
  
  tibble(
    band = band,
    n = nrow(df_wide),
    
    pre_mean = mean(df_wide$before),
    pre_sd = sd(df_wide$before),
    
    post_mean = mean(df_wide$after),
    post_sd = sd(df_wide$after),
    
    mean_difference = mean(df_wide$diff),
    diff_CI_low = test$conf.int[1],
    diff_CI_high = test$conf.int[2],
    
    shapiro_W = unname(normality$statistic),
    shapiro_p = normality$p.value,
    
    t = unname(test$statistic),
    df = unname(test$parameter),
    p = test$p.value,
    
    d_av = es$d_av,
    d_CI_low = es$CI_low,
    d_CI_high = es$CI_high
  )
}

# Run the three analyses
coherence_results <- bind_rows(
  analyse_coherence(df_correlation, "zmeand", "Delta"),
  analyse_coherence(df_correlation, "zmeana", "Alpha"),
  analyse_coherence(df_correlation, "zmeanb", "Beta")
)

print(coherence_results, width = Inf)

# ==========================================
# REPEATED MEASURES CORRELATION
# ==========================================

run_rmcorr <- function(df, predictor, outcome) {
  
  # Retain complete pairs for both variables
  
  dat <- df %>%
    transmute(
      name = factor(name),
      condition = condition,
      x = .data[[predictor]],
      y = .data[[outcome]]
    ) %>%
    filter(is.finite(x), is.finite(y)) %>%
    group_by(name) %>%
    filter(
      n() == 2,
      n_distinct(condition) == 2
    ) %>%
    ungroup() %>%
    droplevels()
  
  # Repeated-measures correlation
  
  fit <- rmcorr::rmcorr(
    participant = name,
    measure1 = x,
    measure2 = y,
    dataset = dat,
    CI.level = 0.95
  )
  
  # Extract results
  
  results <- tibble(
    outcome = outcome,
    predictor = predictor,
    n = n_distinct(dat$name),
    r = fit$r,
    df = fit$df,
    p = fit$p,
    CI_low = fit$CI[1],
    CI_high = fit$CI[2]
  )
  
  return(list(
    model = fit,
    results = results
  ))
}

# ==========================================
# MVC CORRELATIONS
# ==========================================

mvc_variables <- c(
  "mi_tendon", "mi_gl",
  "mdr_ts",
  "isi_ts",
  "zmeand", "zmeana", "zmeanb"
)

mvc_correlations <- lapply(
  mvc_variables,
  function(variable) {
    run_rmcorr(df_correlation, variable, "mvc")
  }
)

names(mvc_correlations) <- mvc_variables

# ==========================================
# ROM CORRELATIONS
# ==========================================

rom_variables <- c("mi_tendon", "mi_gl")

rom_correlations <- lapply(
  rom_variables,
  function(variable) {
    run_rmcorr(df_correlation, variable, "rom")
  }
)

names(rom_correlations) <- rom_variables

# ==========================================
# PLOT ALL RESULTS
# ==========================================
par(mfrow = c(2, 3))

plot(mvc_correlations$mi_tendon$model,
     xlab = "Achilles tendon shear modulus",
     ylab = "MVC torque")

plot(mvc_correlations$zmeana$model,
     xlab = "Alpha-band coherence",
     ylab = "MVC torque")

plot(mvc_correlations$zmeanb$model,
     xlab = "Beta-band coherence",
     ylab = "MVC torque")

plot(rom_correlations$mi_tendon$model,
     xlab = "Achilles tendon shear modulus",
     ylab = "ROM")

plot(rom_correlations$mi_gl$model,
     xlab = "GL shear modulus",
     ylab = "ROM")

par(mfrow = c(1, 1))
```
