## Supplementary material for "High-intensity static stretching induces concurrent adaptations in neural drive and muscle-tendon mechanical properties": 4.new_analysis_dischargerate_expected.R

```
# Set the directory containing the data
library("rstudioapi") # Load rstudioapi package
setwd(dirname(getActiveDocumentContext()$path)) # Set Working Directory to Source File Location

rm(list = ls())

##### Install required packages (typical packages I use) ##### 
if(!require(pacman)) install.packages("pacman") # this verify if pacman is installed, if not install it
pacman::p_load(plyr,ggpubr,rstatix,janitor,ggplot2,RColorBrewer,tidyverse,
               lmerTest,broom,gt,patchwork,arm,vtable,ggridges,emmeans,rmcorr,
               MOTE,survival,coin,effsize) # upload and set in the library all the packages into brackets

#### Read the data ####
df_correlation = read.csv("dataframe_coherence_correlation_final.csv") %>% 
  clean_names() # read data and adjust column titles  
df_correlation = 
  df_correlation %>%
  mutate(
    name = factor(participant),
    condition = factor(condition,levels = c("before", "after")),
    muscle = factor(muscle,levels = "ts"),
    # Numeric coding for participant-specific slopes
    post = as.numeric(condition == "after"))

df_matched_mu = read.csv("dataframe_matched_motorunits_final.csv") %>% 
  clean_names() # read data and adjust column titles
df_matched_mu = 
  df_matched_mu %>%
  mutate(
    participant = factor(participant),
    condition = factor(condition,levels = c("before", "after")),
    muscle = factor(muscle,levels = c("gm", "sol")),
    # Numeric coding for participant-specific slopes
    post = as.numeric(condition == "after")) %>%
  # Include only accepted motor units
  filter(ok == "y")
df_matched_mu <- df_matched_mu %>%
  mutate(unit_id = interaction(participant,muscle,mu,drop = TRUE))

# ==========================================
# META-REGRESSION COEFFICIENTS
# Inglis et al. (2025)
# ==========================================
slope_gm  <- 0.092
slope_sol <- 0.069

# ==========================================
# OBSERVED AND PREDICTED CHANGES IN MDR
# ==========================================
df_prediction <- df_correlation %>%
  dplyr::select(
    name, condition, mvc, mdr_gm, mdr_sol
  ) %>%
  pivot_wider(
    names_from = condition,
    values_from = c(mvc, mdr_gm, mdr_sol)
  ) %>%
  mutate(
    # Absolute target torque (Nm)
    target_torque = mvc_before * 0.10,
    
    # Relative contraction intensity (%MVC)
    relative_pre = 10,
    
    relative_post = 100 * target_torque / mvc_after,
    
    # Change in relative contraction intensity
    delta_relative = relative_post - relative_pre,
    
    # Predicted changes in MDR
    predicted_gm = slope_gm * delta_relative,
    predicted_sol = slope_sol * delta_relative,
    
    # Observed changes in MDR
    observed_gm = mdr_gm_after - mdr_gm_before,
    observed_sol = mdr_sol_after - mdr_sol_before,
    
    # Observed minus predicted changes
    excess_gm = observed_gm - predicted_gm,
    excess_sol = observed_sol - predicted_sol,
    
    # Average across muscles (equal weighting)
    predicted_ts = (predicted_gm + predicted_sol) / 2,
    observed_ts = (observed_gm + observed_sol) / 2,
    excess_ts = (excess_gm + excess_sol) / 2
  )

print(df_prediction, n = Inf, width = Inf)

# ==========================================
# NORMALITY OF OBSERVED-PREDICTED DIFFERENCES
# ==========================================
shapiro.test(df_prediction$excess_ts)

# ==========================================
# OBSERVED VS. PREDICTED CHANGES
# ==========================================
# Average across muscles
t.test(
  df_prediction$excess_ts,
  mu = 0
)

# ==========================================
# CALCULATE RELATIVE CONTRACTION INTENSITY
# ==========================================
df_relative_mvc <- df_correlation %>%
  dplyr::select(participant, condition, mvc) %>%
  pivot_wider(
    names_from = condition,
    values_from = mvc
  ) %>%
  mutate(
    target_torque = before * 0.10,
    
    relative_post = 100 * target_torque / after,
    
    delta_relative = relative_post - 10
  ) %>%
  dplyr::select(participant, delta_relative)

# ==========================================
# ADJUST MDR FOR PREDICTED CHANGES
# ==========================================
df_matched_pred <- df_matched_mu %>%
  mutate(
    participant = as.character(participant)
  ) %>%
  left_join(
    df_relative_mvc,
    by = c("participant" = "participant")
  ) %>%
  mutate(
    participant = factor(participant),
    
    # Muscle-specific rate-coding coefficients
    slope = case_when(
      muscle == "gm"  ~ 0.092,
      muscle == "sol" ~ 0.069,
      TRUE ~ NA_real_
    ),
    
    # Predicted change (zero for pre)
    predicted_mdr = post * slope * delta_relative,
    
    # Adjusted MDR
    mdr_adjusted = mdr - predicted_mdr
  )

# ==========================================
# MDR ADJUSTED FOR RELATIVE CONTRACTION
# INTENSITY - TRACKED MOTOR UNITS
# ==========================================
fit_lmm3 <- lmer(
  mdr_adjusted ~ condition * muscle +
    (1 | participant) +
    (1 + post || participant:muscle) +
    (1 | unit_id),
  data = df_matched_pred,
  REML = TRUE
)
anova(fit_lmm3, ddf="Kenward-Roger")
emms3 =  emmeans(fit_lmm3, "condition")
pairs(emms3, adjust = "tukey")
confint(pairs(emms3, adjust = "tukey"))

# ==========================================
# PLOT PREDICTED MDR VS OBSERVED MDR
# ==========================================
df_plot_prediction <- df_prediction %>%
  dplyr::select(
    name,
    predicted_ts, observed_ts
  ) %>%
  pivot_longer(
    cols = -name,
    names_to = c("estimate", "muscle"),
    names_sep = "_",
    values_to = "delta_mdr"
  ) %>%
  group_by(name, muscle) %>%
  filter(
    n() == 2,
    all(is.finite(delta_mdr))
  ) %>%
  ungroup() %>%
  mutate(
    estimate = factor(
      estimate,
      levels = c("predicted", "observed"),
      labels = c("Predicted", "Observed")
    ),
    muscle = factor(
      muscle,
      levels = c("ts"),
      labels = c("TS")
    )
  )

ggplot(
  df_plot_prediction,
  aes(x = estimate, y = delta_mdr)
) +
  geom_hline(
    yintercept = 0,
    linetype = "dashed",
    colour = "gray50"
  ) +
  geom_line(
    aes(group = name),
    colour = "gray70"
  ) +
  geom_boxplot(
    aes(fill = estimate),
    width = 0.25,
    alpha = 0.2,
    outlier.shape = NA
  ) +
  geom_point(
    aes(colour = estimate),
    size = 3
  ) +
  scale_colour_manual(
    values = c("gray50", "#009E73")
  ) +
  scale_fill_manual(
    values = c("gray50", "#009E73")
  ) +
  labs(
    x = NULL,
    y = expression(Delta * "MDR (pps)")
  ) +
  theme_minimal() +
  theme(
    legend.position = "none",
    axis.text = element_text(size = 14),
    axis.title = element_text(size = 18),
    strip.text = element_text(size = 16)
  )
```
