## Supplementary material for "High-intensity static stretching induces concurrent adaptations in neural drive and muscle-tendon mechanical properties": README.pdf

### Title


### Supplementary Material

The Supplementary Material contains individual participant- and motor unit-level data, together with the R scripts used to perform the statistical analyses presented in the manuscript. These files are provided to facilitate the reproducibility of the statistical analyses. All datasets are provided in comma-separated values (CSV) format. Missing observations are indicated by NA or empty cells. The statistical scripts are provided in R format and include the required R packages and procedures for importing, processing, analyzing, and visualizing the supplied data.

### 1. Supplementary datasets

#### Supplementary Table S1 — Functional and mechanical properties (dataframe_mechanical_functional_final.csv)

This file contains individual participant-level measurements of peak maximal voluntary isometric contraction (MVC) torque, coefficient of variation of torque during submaximal contractions, ankle range of motion (ROM), and shear modulus of the gastrocnemius lateralis and Achilles tendon before and after stretching.

#### Supplementary Table S2 — All identified motor units (dataframe_unmatched_motorunits_final.csv)

This file contains the mean discharge rate and coefficient of variation of the inter-spike interval of individual motor units identified from the gastrocnemius medialis and soleus before and after stretching, irrespective of whether they were successfully tracked between conditions.

##### Supplementary Table S3 — Tracked motor units (dataframe_matched_motorunits_final.csv)

This file contains the mean discharge rate and coefficient of variation of the inter-spike interval of individual motor units successfully tracked between the pre- and post-stretching conditions. Motor unit identifiers are provided to enable the identification of the same motor units across conditions.

##### Supplementary Table S4 — Motor unit coherence and participant-level outcomes (dataframe_coherence_correlation_final.csv)

This file contains individual participant-level measurements of functional, mechanical, and neural properties before and after stretching. Neural variables include the average z-transformed coherence within the $\delta$ (1–5 Hz), $\alpha$ (5–15 Hz), and $\beta$ (15–35 Hz) frequency bands, as well as the mean discharge rate and coefficient of variation of the inter-spike interval of tracked motor units, calculated separately for the gastrocnemius medialis and soleus and for motor units pooled across both muscles. These data were used for the statistical comparisons of motor unit coherence, repeated-measures correlation analyses, and the estimation of changes in relative contraction intensity following stretching.

#### Dictionary for Tables S1-S4

| Variable | Description | Unit |
| --- | --- | --- |
| **participant** | Participant identification code | — |
| **condition** | Experimental condition | — |
| **muscle** | Muscle group | — |
| **mvc** | Peak MVC torque | Nm |
| **rom** | Ankle range of motion | ° |
| **mi_gl** | Gastrocnemius lateralis shear modulus | kPa |
| **mi_tendon** | Achilles tendon shear modulus | kPa |
| **mdr_gm** | Mean discharge rate of gastrocnemius medialis motor units | pps |
| **mdr_sol** | Mean discharge rate of soleus motor units | pps |
| **mdr_ts** | Mean discharge rate of motor units pooled across muscles | pps |
| **isi_gm** | Mean ISI CoV of gastrocnemius medialis motor units | % |
| **isi_sol** | Mean ISI CoV of soleus motor units | % |
| **isi_ts** | Mean ISI CoV of motor units pooled across muscles | % |
| **zmeand** | Average z-transformed coherence within the $\delta$ band (1–5 Hz) | a.u. |

| | | |
|---|---|---|
| **zmeana** | Average z-transformed coherence within the α band (5–15 Hz) | a.u. |
| **zmeanb** | Average z-transformed coherence within the β band (15–35 Hz) | a.u. |
| **ok** | Motor unit quality control (y = accepted; n = excluded) | — |
| **mu** | Tracked motor unit identifier within participant and muscle (Table S3 only) | — |

#### 2. Supplementary statistical analysis scripts

##### Supplementary Code S1 — Functional and mechanical analyses (1.stats_functional_mec_finalpaper.R)

R script used to assess changes in functional and mechanical properties following stretching, including normality assessments, paired-samples t-tests, Wilcoxon signed-rank tests, standardized effect sizes (Cohen’s $d_{av}$), and their 95% confidence intervals. The script also includes code for visualizing individual and group-level responses.

##### Supplementary Code S2 — Motor unit discharge behavior (2.stats_mu_finalpaper.R)

R script used to quantify the number of identified and tracked motor units and to investigate changes in mean discharge rate and coefficient of variation of the inter-spike interval using linear mixed-effects models. Separate models are fitted for all identified and tracked motor units. The script includes the final fixed- and random-effects specifications, Type III ANOVA with the Kenward–Roger approximation, estimated marginal mean contrasts and their 95% confidence intervals, and visualization of motor unit discharge rate distributions.

##### Supplementary Code S3 — Coherence and repeated-measures correlation analyses (3.stats_coherence_correlations_finalpaper.R)

R script used to assess changes in average z-transformed coherence within the δ, α, and β frequency bands following stretching, including paired-samples t-tests and standardized effect sizes. The script also includes repeated-measures correlation analyses investigating within-participant associations between functional outcomes and mechanical or neural variables, together with their corresponding visualization code.

##### Supplementary Code S4 — Adjustment of motor unit discharge rate for relative contraction intensity (4.new_analysis_dischargerate_expected.R)

R script used to determine whether changes in motor unit mean discharge rate following stretching exceeded those predicted from changes in relative contraction intensity. Muscle-specific estimates derived from the meta-regression of Inglis et al. (2025) are used to calculate the expected changes in discharge rate. The script includes participant-level comparisons between observed and predicted changes, as well as the linear mixed-effects model fitted to the adjusted discharge rates of tracked motor units.
